# Beyond seizure control: Fenfluramine attenuates recurrent seizure-associated apneas without reducing seizure severity in Dravet syndrome mice

**DOI:** 10.64898/2026.12.19.775490

**Authors:** Krystal M. Santiago-Colon, Yiannos Demetriou, Nagham Eldroubi, Keiko Arakawa, Ruitao Shen, Elizabeth Schmidt, Xiaogang Zhang, Kashvi Gupta, Alexander Hollier, Farah Abdelhak, Megan Lee, Silvia Abassi, Anam Noor, Joseph Barden, Andrew Escayg, Jennifer C. Wong, Erica S. Levitt, Joanna Mattis

## Abstract

Sudden Unexpected Death in Epilepsy (SUDEP) is a major cause of premature mortality, but whether seizure-associated vulnerability can be targeted beyond seizure suppression remains unclear. Although frequent bilateral tonic-clonic seizures are the strongest clinical risk factor for SUDEP, it remains unknown whether recurrent seizures merely increase cumulative risk across independent events or whether they heighten vulnerability during subsequent events. We examined the effects of recurrent seizures on mortality, behavioral seizure severity, and peri-ictal respiration in a preclinical mouse model of Dravet syndrome (DS). Repeated hyperthermia-induced seizures significantly increased short-term mortality compared with genotype-matched mice without experimental manipulation. During subsequent seizures, DS mice in this high-risk group exhibited longer and more severe seizures and disordered ictal respiration with prolonged apneas. Fenfluramine, a serotonergic therapy approved for DS, markedly attenuated ictal apneas without a detectable reduction in seizure duration or severity. These findings support a dynamic model of seizure-associated respiratory vulnerability and demonstrate that prolonged ictal apneas are pharmacologically dissociable from measured seizure severity. Targeting peri-ictal respiratory dysfunction may therefore complement seizure suppression as a strategy to reduce SUDEP risk.

## INTRODUCTION

Sudden Unexpected Death in Epilepsy (SUDEP) is a leading cause of death for people with epilepsy (Devinsky et al., 2016). SUDEP is defined as a sudden, unexpected, witnessed or unwitnessed, non-traumatic and non-drowning death of a person with epilepsy, excluding status epilepticus or postmortem identification of a structural or toxicological cause of death (Nashef, 1997). Large population studies have identified SUDEP incidence rates of ∼0.35-1 cases per 1,000 patient-years, increasing to ∼1-2.5 in patients with chronic refractory epilepsy, and as high as 9 cases per 1,000 patient-years in epilepsy surgery candidates (Mohanraj et al., 2006; Shorvon and Tomson, 2011; Thurman et al., 2014; Tomson et al., 2008). At the population level, SUDEP ranks second only to stroke as a cause of years of life lost from neurologic disease (Thurman et al., 2014). Despite this, epileptologists today have no therapeutic tools – beyond antiseizure medications – with which to reduce SUDEP risk.

As SUDEP occurs unexpectedly and is typically unwitnessed, it has been challenging to study in the clinical population. The landmark retrospective MORTEMUS study examined seizure-associated cardiorespiratory arrests in monitored patients and identified a sequence of early postictal respiratory dysfunction followed by terminal apnea (Ryvlin et al., 2013). A more recent multicenter, prospective observational study of children and adults with epilepsy, encompassing nearly 8000 person-years, identified an association between peri-ictal apnea and increased SUDEP risk (Ochoa-Urrea et al., 2025). Multiple animal models of SUDEP have also identified early apnea as a signature of fatal seizures (e.g., (Wenker et al., 2021)).

Frequent seizures, especially bilateral tonic-clonic seizures, are correlated with a highly elevated SUDEP risk (e.g., (DeGiorgio et al., 2019; Ochoa-Urrea et al., 2025)). If a given seizure carries a fixed risk of SUDEP, then indeed more seizures would result in a higher aggregate risk. However, it may also be the case that a given seizure modifies central respiratory circuits such that the *per-seizure* SUDEP risk is increased subsequently. The latter possibility is intriguing since it raises the possibility of “anti-SUDEP” therapies (distinct from antiseizure medications) designed to prevent SUDEP even in the context of refractory epilepsy.

Serotonergic raphe neurons are central chemoreceptors that directly regulate both respiratory and non-respiratory responses to elevated CO2 (Buchanan and Richerson, 2010; Hodges et al., 2008; Richerson, 2004), and are thus candidate contributors to seizure-associated respiratory arrest. In mice lacking nearly all serotonergic neurons, seizures had significantly elevated associated mortality (Buchanan et al., 2014). Endogenously, in wild-type rats, medullary serotonergic neurons demonstrate reduced firing during acute evoked seizures (Zhan et al., 2016). Conversely, a growing literature suggests that amplification of serotonergic signaling is protective. Peri-ictal activation of serotonergic neurons in the dorsal raphe reduced incidence of acoustic seizure-induced respiratory arrest in DBA/1 mice (Zhang et al., 2018) and acute mortality associated with electrically induced seizures in WT mice (Petrucci et al., 2024, 2021).

In this study, we sought to answer two questions: (1) do seizures trigger an increase in ictal respiratory vulnerability such that SUDEP risk from subsequent seizures becomes elevated, and (2) can such increased risk be attenuated by amplification of serotonergic signaling? To address these questions, we used a mouse model of Dravet syndrome (DS), a severe developmental and epileptic encephalopathy primarily caused by pathogenic variants in *SCN1A*, which encodes the Na_v_1.1 voltage-gated sodium channel alpha subunit (Claes et al., 2001; Depienne et al., 2009; Zuberi et al., 2011). DS is characterized by treatment-resistant epilepsy including seizures triggered by fevers (Villas et al., 2017), and by high rates of SUDEP, which accounts for approximately half of premature mortality in the clinical population (Sakauchi et al., 2011; Shmuely et al., 2016). Mouse models of DS also exhibit high mortality rates (Kalume et al., 2013; Kuo et al., 2019; Ogiwara et al., 2007; Yu et al., 2006) as well as hyperthermia-sensitive seizures that enable experimental control over the timing and frequency of naturalistic seizures *in vivo* (e.g., (Mattis et al., 2022; Santiago-Colon et al., 2026)).

Using the haploinsufficient *Scn1a^+/-^* DS mouse model, we quantified the impact of repeated seizures on short-term mortality, confirming that mice with induced seizures (“high-risk”; HR) had increased mortality relative to genotype-matched littermates without induced seizures (“low-risk”; LR). We then quantified the peri-ictal respiration in response to the first versus third evoked seizure in the HR group, and in a single challenge seizure in the LR group, identifying significantly prolonged ictal apneas as a selective signature of repeated seizures. Finally, we measured the ictal respiratory pattern in HR mice treated with fenfluramine (FFA), an enhancer of serotonergic signaling recently FDA-approved for DS (Lagae et al., 2019), that has been shown to normalize the hypercapnic ventilatory response (Teran et al., 2023) and to reduce spontaneous seizure-induced mortality (Guo et al., 2024) in DS models. Surprisingly, we found that FFA did not reduce seizure duration or severity in the HR DS mice, yet abolished prolonged ictal apneas, suggesting that seizure severity and SUDEP are driven by dissociable mechanisms, and that serotonergic networks can be targeted by “anti-SUDEP” therapies.

## METHODS

### Experimental animals

All animal procedures were approved by the Institutional Animal Care and Use Committee (IACUC) at either the University of Michigan or Emory University (see below) and conducted in accordance with applicable guidelines.

Mice were housed under a 12-hour light/dark cycle with unrestricted access to food and water. Genotypes were determined by polymerase chain reaction (PCR) analysis of toe tissue collected by distal phalanx amputation between postnatal day (P)5 and P10, or by tail snips performed at P12.

*Scn1a*-haploinsufficient (*Scn1a*^+/-^; RRID: MMRRC_037107-JAX) mice were maintained on a 129S6.SvEvTac (129S) background. Experimental DS mice were generated by crossing 129S. *Scn1a*^+/-^ mice with wild-type C57BL/6J mice (B6; Jackson Laboratories, strain 000664; RRID: IMSR_JAX:000664), producing offspring on a 50:50 129S:B6 genetic background. *Scn1a*^+/+^ (WT) littermates served as experimental controls.

Experiments involving hyperthermia-induced seizures were performed at the University of Michigan. Ages at drug administration and hyperthermia-induced seizure testing are specified in the respective experimental protocols, ranging from P18-23. These experiments were all performed prior to weaning. Male and female mice were included in balanced proportions, and subgroup analyses were performed to assess sex effects.

Experiments involving 6-Hz stimulation, chemoconvulsant administration, and spontaneous seizures were performed at Emory University using separate cohorts from the same *Scn1a* knockout line and genetic background. For these paradigms, experiments were conducted in male DS mice and WT littermates aged 2-4 months.

### Seizure types: induction, monitoring, scoring, and quantification

#### Hyperthermia-evoked seizures

Experimental mice were gradually heated in matched pairs of DS mice and WT littermate controls. To facilitate rapid transfer of mice at seizure onset (from the heating chamber to the plethysmography chambers), internal body temperature during heating was calculated not via direct measurement from these experimental mice, but from an additional WT mouse heated in parallel, in which a rectal temperature probe was secured. The recorded temperature of this mouse was used as a proxy for the associated experimental mice.

When a DS mouse exhibited a behaviorally identified seizure, both the DS mouse and its corresponding WT control were rapidly removed from the heating chamber and returned to plethysmography chambers. Heating was terminated if no seizure occurred before the measured temperature reached 42.5 °C.

Behavioral seizure activity was assessed from video recordings. For alignment with plethysmography, time zero was defined as chamber closure after the mouse was returned following hyperthermia-induced seizure onset. Seizure offset was determined independently by two experimenters, primarily from video recordings, supplemented by plethysmography when behavioral seizure offset was ambiguous. When their offset timestamps differed by ≤ 10 s, the first experimenter’s timestamp was retained; when timestamps differed by > 10 s, both experimenters reviewed the video together to establish a consensus.

Maximum Racine scores were also determined independently by two experimenters. Scores 1-3 encompassed whisker trembling, facial twitching, or unilateral forelimb jerking. Scores 4-5 encompassed walking or stomping, bilateral forelimb jerking, or lying flattened in the chamber. Score 6 encompassed rapid jumping and tonic-clonic “running” convulsions while lying on the side; a single experimenter further reviewed these seizures to assign onset and offset timestamps to tonic-clonic intervals. Score 7 indicated seizures resulting in death.

Behavioral timestamps and respiratory events were imported into R and processed using a custom script in RStudio (R Core Team, 2026; Posit team, 2026) to generate seizure raster plots. Trials without video recordings and with spontaneous seizures were excluded from these visualizations. Ictal apnea intervals were imported from the plethysmography analysis. Mortality annotations were assigned using animal death records.

#### 6-Hz stimulation-evoked seizures

6-Hz seizures were induced as previously described (Wong et al., 2021a, 2021b, 2019, 2016; Wong and Escayg, 2024). A topical anesthetic (0.5% proparacaine hydrochloride ophthalmic solution; MedVet) was applied to the cornea. Mice were manually restrained and subjected to corneal stimulation using an ECT Unit 57800 (Ugo Basile) at a current intensity of 20 mA.

Behavioral seizures were scored on a modified Racine scale: Score 0, no abnormal behavior; Score 1, immobile for > 3 seconds; Score 2, rearing, forelimb clonus, head bobbing; and Score 3, bilateral tonic-clonic (BTC) seizure with loss of posture. Score 4 was assigned to mice that exhibited a BTC seizure and died within the 30-minute pre-treatment time prior to 6 Hz seizure induction.

#### Pentylenetetrazole (PTZ)-evoked seizures

PTZ-evoked seizures were induced as previously described (Wong et al., 2021a; Wong and Escayg, 2024). DS mice and WT littermates were administered PTZ subcutaneously (100 mg/kg). Latencies to the first myoclonic jerk and GTCS were recorded during a 30-minute observation period.

#### Spontaneous seizures

Cortical electroencephalogram (EEG) electrodes were implanted in DS mice as previously described (Wong et al., 2021a). Briefly, four cortical electrodes (Vintage Machine Supplies) were implanted in the skull, and two fine-wire electrodes were placed in the neck muscles for electromyography (EMG) recordings.

Mice were allowed 1 week to recover from surgery before recording. Continuous video/EEG recordings were obtained over 6 weeks, comprising 2 weeks at baseline, 2 weeks during FFA administration, and 2 weeks following drug cessation. EEG/EMG signals were acquired using Stellate Harmonie rodent EEG software. Seizures were identified as high-frequency discharges with an amplitude at least twice the background EEG that persisted for at least 3 s. Behavioral seizure activity was confirmed using synchronized video recordings.

Seizure frequency and duration were quantified for each mouse. For comparisons across baseline, FFA treatment, and washout, total seizure counts, and mean seizure durations were calculated separately for each mouse over each 2-week phase. Measurements were matched across phases, with the mouse as the independent experimental unit, as described in the Statistical Analysis section.

### Fenfluramine administration

#### Intraperitoneal

Fenfluramine hydrochloride (FFA; Sigma or Cayman Chemical Company) was dissolved in sterile 0.9% saline; saline served as the vehicle (VEH) control.

For chronic treatment during the hyperthermia protocol, mice received FFA (10 mg/kg) or VEH twice daily (9:00 am and 5:00 pm), beginning on the evening of P18 and ending on the morning of P22. For acute treatment, mice received a single dose of FFA (20 mg/kg) or VEH administered 45-60 minutes before the P22 hyperthermia challenge.

For the 6-Hz dose-response experiments, DS mice and WT littermates received FFA at 10, 17, or 30 mg/kg, or VEH, 30 minutes before stimulation. For PTZ experiments, mice received FFA (17 mg/kg) or VEH 30 minutes before PTZ administration.

#### Osmotic minipump

Mice were implanted intraperitoneally with osmotic minipumps (Alzet, model 1002) delivering approximately 25 mg/kg/day of FFA over 2 weeks. Spontaneous seizures were monitored over 6 weeks, comprising 2 weeks each of baseline, FFA treatment, and washout.

### Plethysmography recordings and analysis

#### Data acquisition

Respiratory activity in freely moving mice was monitored using whole-body plethysmography (vivoFlow, Scireq/Emka Technologies) with constant airflow (0.65 L/min) maintained by a bias flow regulator. Respiratory signals were monitored in real time and acquired using Emka IOX2 software. The temperature and humidity of the chamber were measured for each recording and inputted into the IOX2 software.

Each recording session consisted of a 15-minute habituation period followed by a 30-minute baseline recording. Mice were then removed from the plethysmography chamber and placed in a separate heating chamber for hyperthermia-induced seizure induction, as described above. (Note that heating was performed outside the plethysmography chamber because temperature changes interfere with respiratory signal interpretation.) Immediately after behavioral seizure onset, DS mice and their matched WT controls were returned to the plethysmography chambers to record respiration during the remaining ictal period and a 10-minute postictal period.

#### Signal preprocessing and definition of experimental time windows

Plethysmography recordings were analyzed from EDF files containing respiratory flow signals sampled at 1,000 Hz. Analyses used custom Python code available at https://github.com/Joys-Dawn/Plethysmography. The boundaries of the experimental time windows were determined based on the below-described combination of (1) automated detection of chamber-lid opening and closing and (2) video review.

Chamber-lid opening and closing times were identified from sustained changes in the flow-signal baseline. The signal was median-filtered with a 1-second window, and the baseline was estimated from the mode of the filtered-signal histogram. Baseline noise was estimated as 1.4826 times the median absolute deviation of samples within 5 mL/s of the baseline mode. A hysteresis detector entered a plateau when the signal exceeded baseline by the larger of 15 mL/s or 10 times the noise estimate and exited when the signal returned to within the larger of 5 mL/s or 4 times the noise estimate. Candidate plateaus shorter than 60 seconds or extending within 2 seconds of a recording boundary were rejected. Detected closing times were shifted 1 second later and opening times were shifted 1 second earlier to exclude the lid-movement transient. Detected boundaries were reviewed on full-recording and zoomed traces, and corrections were recorded as per-recording overrides.

The first 5 minutes of each recording were excluded as acclimation. Habituation was defined as the interval from 5 to 15 minutes and was truncated if the first lid opening (i.e., mouse removal) occurred earlier. Baseline extended from the subsequent lid closure to lid opening (i.e., the duration of the second interictal recording). The ictal analysis interval began at the lid closure following heat exposure and ended at seizure offset. (Note that therefore all ictal duration metrics in fact omit the first several seconds of the seizure.) The postictal period comprised the first 10 minutes after behavioral seizure offset. Documented period-boundary overrides were applied to recordings with aberrant lid sequences. WT recordings were analyzed over the corresponding intervals defined by their matched DS mice.

Each period was processed separately using a fourth-order Butterworth high-pass filter with a 0.5-Hz cutoff, applied in the forward and reverse directions using second-order sections. Samples exceeding 8 standard deviations (SD) from the period mean were classified as artifacts and replaced by linear interpolation between adjacent valid samples. Interpolation used valid samples from the same period, without a maximum gap-duration limit.

#### Breath segmentation

Breaths were detected after subtraction of a centered 300-ms running mean from the filtered flow signal. Negative-going segments were classified as inspiration and positive-going segments as expiration. Zero crossings defined the initial phase boundaries. Negative segments with a peak magnitude below the larger of 0.02 mL/s or 0.5 times the SD of the centered signal were merged with the adjacent expiratory segment. Segments lasting < 20 ms were also merged with a neighboring segment. A complete breath consisted of an inspiratory segment followed by an expiratory segment.

#### Respiratory parameter extraction

Inspiratory time (Ti) and expiratory time (Te) were calculated from their respective phase boundaries. Total breath-cycle duration (Ttot) was calculated as Ti + Te. Peak inspiratory flow (PIF) was the minimum centered flow during inspiration, and peak expiratory flow (PEF) was the maximum centered flow during expiration. Breath amplitude was calculated as PEF - PIF. Estimated tidal volume (Tv) was calculated as the absolute trapezoidal integral of the filtered, pre-centering flow signal over inspiration.

Events with amplitudes exceeding the period mean plus 4 SD were excluded as high-amplitude movement or chamber artifacts. This one-sided criterion was calculated independently for each recording period. Excluded events did not contribute to parameter summaries, event detection, plots, or statistical analyses.

Respiratory frequency was calculated as 60,000 divided by mean accepted non-apneic Ttot in milliseconds and expressed as breaths/min. This calculation was used for whole-period and pre-apneic summaries. For time-binned plots, respiratory frequency was calculated as accepted breath count divided by analyzed bin duration in minutes. Mean Ti, Te, and Ttot were calculated across accepted non-apneic breaths. Mean PIF, PEF, breath amplitude, and Tv were calculated across all accepted breaths, including apnea-classified breaths.

The inter-breath interval (IBI) irregularity index was calculated as the mean normalized absolute difference between successive breath-cycle durations:

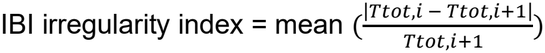

Apnea-classified breaths were excluded before pairing successive breath-cycle durations. For pre-apneic analyses, breaths were paired only within the same pre-apneic window. Breath amplitude CV was calculated as SD divided by mean breath amplitude across all accepted breaths, including apnea-classified breaths.

#### Apnea detection and pre-apneic analyses

Each recording was analyzed in two passes. Baseline breaths were processed first to establish mouse-specific reference values. The median baseline Ttot was used to determine the apnea threshold, whereas the mean and SD of baseline breath amplitude were used for sigh detection. The amplitude threshold for artifact exclusion was calculated independently within each recording period. When no accepted baseline breaths were available or the SD of baseline breath amplitude was zero, reference values were calculated from the corresponding recording period.

A breath was classified as an apnea when Ttot was at least twice the median baseline Ttot and at least 400 ms. Mean detected-apnea duration was calculated only for sessions containing at least one detected apnea. Sessions without detected apneas were omitted from apnea-only summaries. For comparisons including all sessions, an apnea or longest-breath duration endpoint was calculated using mean detected-apnea duration when apneas were present and the mean duration of the longest min(10, *n*) accepted breaths otherwise. Apnea rates were expressed as events/min.

Apnea distributions and pre-apneic respiratory analyses used a pooled cohort of P22 HR DS mice comprising untreated HR mice from the HR/LR experiment and VEH-treated mice from the chronic and acute FFA experiments; LR and FFA-treated mice were excluded. Video-based apnea/posture analyses included 75 ictal apneas lasting ≥ 800 ms from 27 recording sessions in 26 DS mice; this dataset also included P19 recordings, FFA-treated mice, and fatal seizures.

For pre-apneic analysis, prolonged apneas were required to satisfy the baseline-relative apnea criterion and have Ttot ≥ 2 s. The 1 second interval immediately preceding the end of inspiration for each qualifying apnea was extracted. Overlapping intervals were merged, and only complete breaths contained within the extracted intervals were included. Multiple qualifying pre-apneic intervals were pooled within each mouse.

Pre-apneic values were compared with values calculated from the entire ictal period, including the extracted pre-apneic windows, using two-sided paired tests selected according to the distribution of paired differences, as described in the Statistical analysis section. The correlation analysis included all detected ictal apneas with an eligible complete non-apneic breath in the preceding second, without the additional 2 second duration requirement. Frequency and apnea duration were paired at the event level and averaged within each mouse. Pearson correlation was calculated across the resulting mouse-level means, with the mouse as the independent experimental unit.

### Immunostaining, imaging, and quantification of c-Fos-positive neurons

#### Tissue preparation and immunostaining

Mice were transcardially perfused with ice-cold 4% paraformaldehyde (PFA) in 1x phosphate-buffered saline (PBS) 90-110 minutes after the final seizure. Brains were post-fixed in 4% PFA for 24 h and cryoprotected in 30% sucrose in PBS for at least 48 h. Sections were cut at 40 µm using a freezing microtome (Leica Biosystems) and stored at -20 °C in cryoprotectant containing 25% glycerol and 30% ethylene glycol in PBS, adjusted to pH 6.7.

Sections were washed three times in PBS for 10 minutes each, then blocked and permeabilized for 30 minutes in PBS containing 3% normal donkey serum (NDS) and 0.3% Triton X-100. Sections were incubated with rabbit anti-c-Fos primary antibody (1:500; Cell Signaling; RRID:AB_2247211) and goat anti-tryptophan hydroxylase 2 (TPH2) primary antibody (1:500; Abcam; RRID:AB_10898794) in fresh blocking solution for 24 h at 4 °C. Following three 10-minute PBS washes, sections were incubated for 3 h at room temperature with an Alexa Fluor 488-conjugated donkey anti-rabbit secondary antibody (1:500; Jackson ImmunoResearch Labs; RRID:AB_2313584) and Alexa Fluor 647-conjugated donkey anti-goat secondary antibody (1:500; Jackson ImmunoResearch Labs; RRID:AB_2340437) in blocking solution. Sections were then washed three times in PBS for 10 minutes each, incubated with DAPI (1:50,000; ThermoFisher), followed by a final PBS wash. Sections were cover-slipped using PVA-DABCO mounting medium (MilliporeSigma).

#### Fluorescence microscopy

Images were acquired with a Nikon Ni-E or Ti-2 fluorescence microscope. Tiled Z-stacks were obtained scanning the area of interest for each region. To enable relative quantification of LR versus HR c-Fos expression within each region, we kept exposure and magnification settings consistent across all sections and used anatomic landmarks to identify closely matched sections from each mouse.

For the periaqueductal gray (PAG), images were acquired using a 10x air objective (Nikon) and taken across 2-3 representative sections per mouse, landmarked with the aqueduct. For the medullary raphe nucleus (MRN), images were acquired using a 40x air objective (Nikon). Rostral and caudal subregions were identified using Tph2 staining, and 2 sections were imaged per mouse. For the nucleus tractus solitarius (NTS), images were acquired using a 60x oil-immersion objective (Nikon) and taken across 2-3 sections, landmarked with the area postrema and central canal. For the dentate gyrus (DG), images were acquired using a 60x oil-immersion objective (Nikon). Images for quantification were taken from 2 dorsal hippocampal sections centered on the granule cell layer and hilus. For primary somatosensory cortex (S1), images were acquired using a 10x air objective (Nikon) from 1-2 sections per mouse, landmarked with sections containing the DG.

Representative low-magnification c-Fos images were processed in Fiji using background subtraction, thresholding, despeckling, and dilation to generate binary masks of c-Fos+ signal. Masked objects were expanded by 10 pixels to improve visibility and overlaid on outlines of the corresponding brain sections in Adobe Illustrator. These processed images were used for visualization only and not for quantification.

#### Quantification of c-Fos expression

For PAG, S1 and DG, c-Fos quantification was performed using custom Cell Profiler pipelines. TIF files were uploaded to each CellProfiler pipeline and processed blinded to experimental condition. Images were cropped and preprocessed to highlight c-Fos+ nuclei from the background noise of the c-Fos staining images and thresholded to isolate c-Fos+ nuclei further into quantifiable objects. Measurements of the total area of the cropped image and form factor of the initial set of objects were taken. The initial set of objects was further filtered to remove unwanted objects (i.e., non-c-Fos+ nuclei) by form factor to yield a final set of c-Fos+ nuclei.

For MRN and NTS, c-Fos quantification was performed manually by a condition-blinded investigator using Fiji software.

For all regions, the number of c-Fos+ nuclei was divided by the area of the image to obtain the density of c-Fos+ nuclei. Values across multiple sections were averaged within each mouse, such that *n* = mouse for subsequent statistical comparisons.

## Statistical analysis

Data are presented as mean ± SEM or median [25th, 75th percentiles], as indicated in the figure legends and tables. Respiratory factorial-model summaries are presented as mean ± SEM, including parameters analyzed using rank-based factorial methods. The number of experimental replicates (*n*) is indicated in the figure legends and tables and generally refers to independently treated mice. Where individual breaths, apneas, seizures, or daily observations are displayed, their numbers are distinguished from the number of mice. Statistical analyses were performed using MATLAB R2023b and GraphPad Prism version 10.4.1 for Windows (GraphPad Software, Boston, Massachusetts, USA; www.graphpad.com), with additional analyses performed in Python 3.13.9 using statsmodels 0.14.5 for GEE and HC3 ANOVA, pyartool 0.1.0 for ART and ART-C, SciPy 1.16.3, and Pingouin 0.6.1 for mixed ANOVA. The video apnea-duration mixed model was fitted in R 4.6.0 using lme4 2.0.1 and lmerTest 3.2.1. All comparisons were two-sided except the Pearson correlation between pre-apneic respiratory frequency and subsequent apnea duration, which tested for a positive association. Statistical significance was defined as *p* < 0.05, using multiplicity-adjusted *p* values where correction was applied.

### Survival and behavioral seizure analyses

All survival curves were analyzed using Kaplan-Meier methods and compared using log-rank (Mantel-Cox) tests. Survival comparisons included heated DS mice versus non-heated DS mice or heated WT controls, and chronic FFA-treated versus VEH-treated DS mice. Time to bilateral tonic-clonic seizures following PTZ administration was also analyzed using Kaplan-Meier methods; mice that did not experience the relevant event during observation were right-censored at 1,800 s.

Behavioral seizure outcomes were analyzed using paired or independent-group tests according to the experimental design and distribution-based selection procedure described below. Chronic FFA behavioral outcomes were analyzed using mixed ANOVA, ART analysis, or rank-based tests, as indicated in **Table S8**. For each outcome, analyses included only mice with measurements at both P19 and P22. Age-based ART analyses included a subject error term to account for repeated measurements within mice. Post-hoc comparisons used paired *t*-tests, Welch’s *t*-tests, or ART-C, as appropriate. Each FFA dose was compared with VEH within genotype using Dunnett’s multiple-comparisons test. Racine scores following 6-Hz stimulation were analyzed using ordinary two-way ANOVA containing genotype, FFA dose, and their interaction.

Spontaneous seizure frequency and duration were analyzed using one-way repeated-measures ANOVA with Geisser-Greenhouse correction. Total seizure counts and mean seizure durations were calculated separately for each mouse over the 2-week baseline, FFA-treatment, and washout phases. Measurements were matched across phases, with the mouse as the independent experimental unit. Dunnett’s multiple-comparisons tests compared FFA treatment and washout with baseline. Individual daily counts and seizure durations were displayed to illustrate within-mouse variation but were not treated as independent biological replicates.

### Factorial and repeated-measures respiratory analyses

Ictal respiratory outcomes were analyzed using factorial models containing genotype, experimental condition, and their interaction. Experimental condition was risk group for HR-LR comparisons and treatment for chronic and acute FFA comparisons. Parameters analyzed parametrically used ordinary least-squares models with Type II tests and HC3 heteroskedasticity-consistent covariance estimates. Parameters analyzed using rank-based factorial methods used aligned rank transform (ART) analysis, with aligned rank transform contrasts (ART-C) for the indicated follow-up comparisons. Selection between HC3 ANOVA and ART was based on pooled within-cell residuals. ART was selected when absolute skewness exceeded 2, absolute excess kurtosis exceeded 7, or Shapiro-Wilk p was < 0.05. ART was accepted when aligned-response sums were within 10⁻⁷ of zero and off-target effects had p ≥ 0.05 and partial η² < 0.05; otherwise, the original parametric model was retained.

Repeated and partially repeated respiratory measurements were analyzed using Gaussian generalized estimating equations (GEE), with mouse as the clustering variable, an exchangeable working correlation, and sandwich covariance estimates. GEE analyses included all available observations, including those from mice with measurements at only one age. Ictal comparisons between P19 and P22 contained genotype, age, and their interaction. Within-DS HR age comparisons used age-only GEE models. Models spanning baseline, ictal, and postictal periods included period as a repeated factor. P22 models contained genotype, risk group or treatment, period, and their interactions. Longitudinal models within the HR cohort contained genotype, age, period, and their interactions. Terms involving the three-level period factor were assessed using joint Wald tests.

DS ictal comparisons between HR and LR groups or between FFA and VEH groups were conducted irrespective of whether the corresponding factorial interaction was significant. These comparisons used Welch’s *t*-tests or ART-C, as indicated in **Tables S3**, **S9**, and **S11**. Additional DS ictal age and treatment comparisons in the chronic FFA experiments were conducted as standalone paired or independent-group tests; paired age comparisons included only mice with measurements at both ages.

### Focused comparisons and test selection

The primary HR versus LR respiratory comparison excluded recordings that included fatal apneas.

Focused independent-group comparisons included male versus female DS mice at P22 and DS mice recorded at P19 that survived to P22 versus those that died before P22. The survival analysis pooled untreated HR DS mice from the HR/LR experiment and VEH-treated DS mice from the chronic FFA experiment. Mice that died during the P22 seizure-induction protocol were classified as having survived to P22. Sex analyses used a pooled cohort of P22 HR DS mice comprising untreated HR mice from the HR/LR experiment and VEH-treated mice from the chronic and acute FFA experiments. (LR and FFA-treated mice were excluded.)

Independent comparisons used Welch’s *t*-tests unless pooled within-group residuals had absolute skewness > 2, absolute excess kurtosis > 7, or Shapiro-Wilk *p <* 0.05, in which case two-sided Mann-Whitney *U* tests were used. Paired comparisons applied the same distribution-based criteria to paired differences and used paired *t*-tests or two-sided Wilcoxon signed-rank tests.

For pre-apneic respiratory analyses, qualifying windows were pooled within each mouse and compared with the corresponding measurements from that mouse’s entire ictal period, including those windows.

Respiratory frequency, IBI irregularity index, and breath amplitude CV were analyzed using paired *t*-tests; mean breath amplitude was analyzed using the Wilcoxon signed-rank test. The mouse was the independent experimental unit. These four focused comparisons were reported without multiplicity correction. A one-sided Pearson correlation tested for a positive association between mouse-level mean pre-apneic respiratory frequency and mean subsequent apnea duration, with the mouse as the independent experimental unit.

Video-scored apnea durations were log-transformed and analyzed using a linear mixed-effects model with posture category as a fixed effect and mouse as a random intercept. The model was fitted by restricted maximum likelihood, and the posture comparison used a two-sided t-test with Satterthwaite degrees of freedom.

For comparisons of seizure severity, seizures were classified according to whether whole-body flexion accompanied at least one ictal apnea. Seizure duration and tonic-clonic duration were averaged across recording sessions within each mouse. Comparisons between groups used two-sided exact Mann-Whitney U tests, with the mouse as the independent experimental unit.

c-Fos+ cell densities were compared between HR and LR mice using two-sided unpaired t-tests for the NTS, DG, and S1, and Welch’s t-test for the PAG. MRN cell densities were analyzed using two-way repeated-measures ANOVA, followed by unadjusted Fisher’s least significant difference comparisons.

### Multiple comparisons

Benjamini-Hochberg false discovery rate correction was applied to main-model *p* values within physiological category, analysis type, period, and model effect. Respiratory post-hoc p values were Benjamini-Hochberg-adjusted within each parameter, model, and period; across-period follow-ups were adjusted together within each parameter and model. The three additional chronic FFA respiratory comparisons were adjusted within physiological category and comparison. Chronic FFA behavioral follow-ups were adjusted across the four comparisons for each outcome. When a respiratory post-hoc family contained only a single DS ictal comparison, the unadjusted p value was reported. When multiple comparisons were performed within the same family, the reported p values were Benjamini-Hochberg-adjusted, including those for the ictal apnea or longest-breath duration comparisons in **Figures 2I**, **5G**, and **6F**. Focused sex and survival-group respiratory comparisons were Benjamini-Hochberg-adjusted, as reported in **Tables S5** and **S7**. Dunnett’s and Šídák-adjusted *p* values were reported where those procedures were used. The correction applied to each analysis is identified in the figure legend or table.

## RESULTS

### Repeated evoked seizures increase short-term mortality in juvenile DS mice

Frequent bilateral tonic-clonic seizures are a major known risk factor for SUDEP. To model this risk, we subjected DS mice to repeated hyperthermia-induced seizures during early life at postnatal days (P)19, P21, and P23; a parallel control cohort of genotype-matched mice was not exposed to hyperthermia (**Figure 1A**). Heated DS mice exhibited significantly reduced survival compared with non-heated DS mice (mortality through P23, 56.4% [22/39] versus 16.3% [15/92]; log-rank test, χ²(1) = 25.51, *p* < 0.0001; **Figure 1B**). Survival did not differ significantly between males and females in either cohort (**Figure S1**).

**Figure 1.**
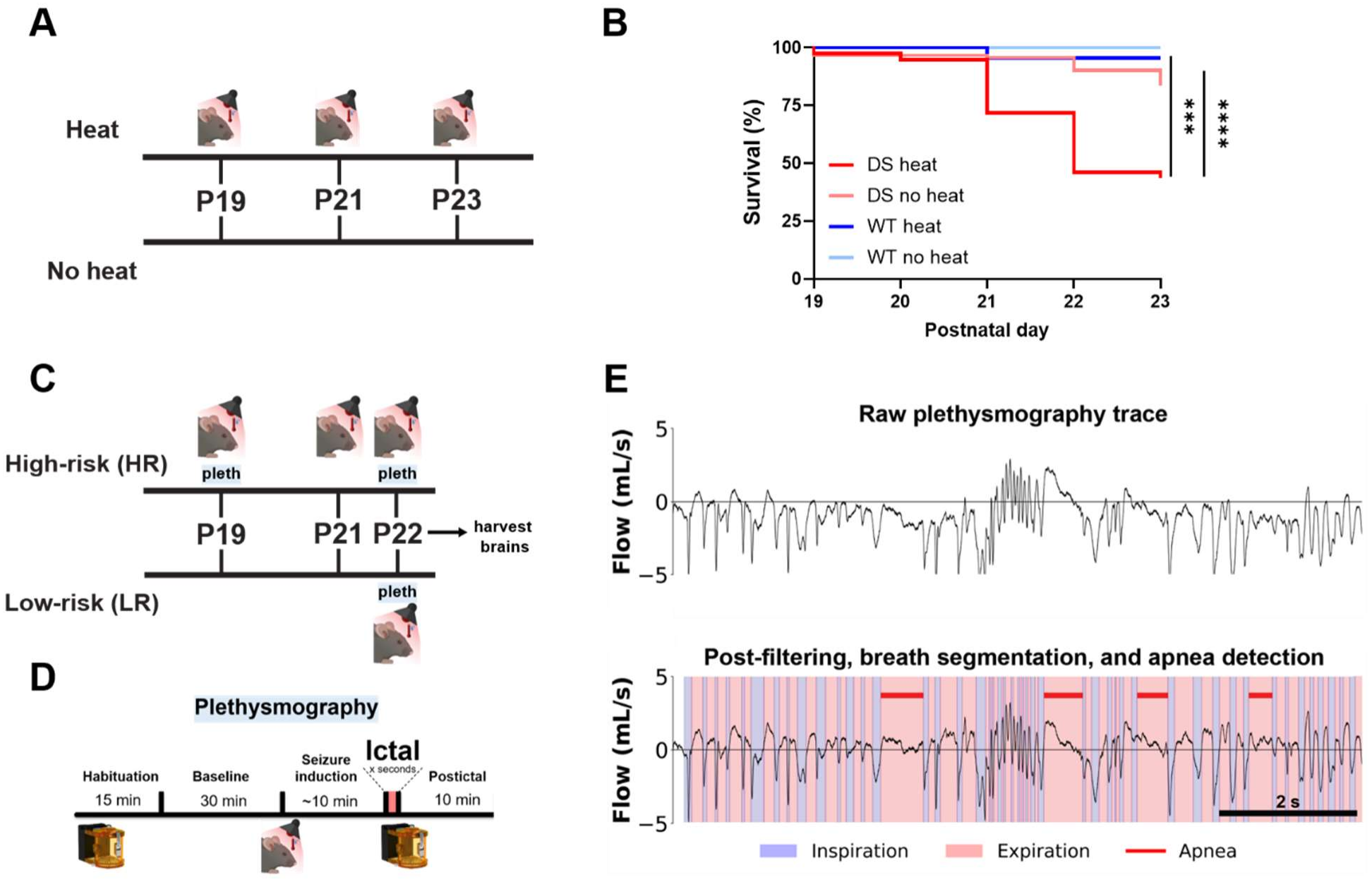
Recurrent hyperthermia-induced seizures increase mortality in DS mice, enabling comparison of respiratory signatures in high-risk and low-risk groups. **(A)** Experimental design for assessing survival following repeated hyperthermia-induced seizures. One cohort was heated at P19, P21, and P23; the other cohort was not heated at any time point. **(B)** Kaplan-Meier survival curves for heated and non-heated DS mice and WT littermate controls. Sample sizes were DS heated, *n* = 39; DS non-heated, *n* = 92; WT heated, *n* = 22; and WT non-heated, *n* = 95. Within the reported interval, deaths occurred in 22/39 heated DS mice, 15/92 non-heated DS mice, 1/22 heated WT mice, and 0/95 non-heated WT mice. Heated DS mice exhibited significantly reduced survival compared with non-heated DS mice (log-rank [Mantel-Cox] test, χ²(1) = 25.51, *p* < 0.0001) and heated WT controls (χ²(1) = 14.66, *p* = 0.0001). *** *p* < 0.001; **** *p* < 0.0001. **(C)** Experimental design enabling within-mouse and between-group comparisons of peri-ictal respiration. HR mice were heated at P19 with plethysmography and at P21 without plethysmography; LR mice were not manipulated at these time points. All mice were heated at P22 with plethysmography. Brains were collected after the P22 seizure (or equivalent heating). **(D)** Plethysmography recordings consisted of habituation (15 min) followed by baseline recording (30 min). Mice were removed from the chamber for hyperthermia-induced seizure induction (∼10 min) and rapidly returned for recording of the ictal period (variable duration) and postictal period (10 min). **(E)** Top: representative raw, unfiltered plethysmography trace. Bottom: the same trace after processing with a fourth-order Butterworth high-pass filter with a 0.5-Hz cutoff, artifact removal and replacement by linear interpolation, and subtraction of a 300-ms running mean. Negative-going segments were classified as inspirations (blue shading) and positive-going segments as expirations (peach shading). Apneas were operationally defined as prolonged breath cycles with a total duration at least twice the mouse’s baseline median breath-cycle duration and at least 400 ms (horizontal red bars; Table S1). Airflow is expressed in mL/s. Scale bar, 2 s.

The significant divergence between survival curves of heated versus non-heated DS mice presented an opportunity to identify ictal signatures associated with elevated short-term mortality risk. To reduce survivorship bias, we opted to move the experimental endpoint from P23 to P22. High-risk (HR) mice were thus heated at P19, P21, and P22 whereas their low-risk (LR) genotype- and age-matched counterparts were heated only at P22 (**Figure 1C**). WT littermate mice underwent equivalent experimental manipulations and served as controls for direct hyperthermia effects.

At P19 (HR mice) and P22 (HR and LR mice) we quantified behavioral seizure metrics: threshold, Racine score, duration, and tonic-clonic duration. We additionally obtained a comprehensive peri-ictal respiratory profile (**Table S1**) by performing whole-body plethysmography across baseline, ictal, and postictal time periods (**Figure 1D**). As ictal plethysmography traces typically contained significant movement artifacts, we applied a high-pass filter to the signal to enable segmentation of inspiratory and expiratory phases as well as detection of apneas (**Figure 1E**). Thus, this experimental paradigm enabled direct comparisons of seizure activity and respiratory parameters during the first versus third evoked seizure, both within mice (HR P19 versus P22) and across mice (HR versus LR P22).

### High-risk DS mice develop seizures that are more severe and associated with prolonged apneas

We quantified the severity of the first versus third evoked seizure both within and across mice (**Table S2**). Seizure duration increased in DS HR mice from P19 to P22 (18.2 ± 2.1 versus 36.2 ± 3.5 s; paired *t*-test, *p* = 0.017) and was greater in HR than LR mice at P22 (17.3 ± 3.0 s in LR mice; Welch’s *t*-test, *p* = 0.0009; **Figure 2A**). Tonic-clonic duration was also greater in HR than LR mice at P22 (7.0 [1.5, 16.5] versus 0.0 [0.0, 0.0] s; Mann-Whitney *U* test, *p* = 0.035); the within-HR P19-P22 comparison approached but did not reach significance (*p* = 0.055; **Figure 2B**; **Table S2**).

**Figure 2.**
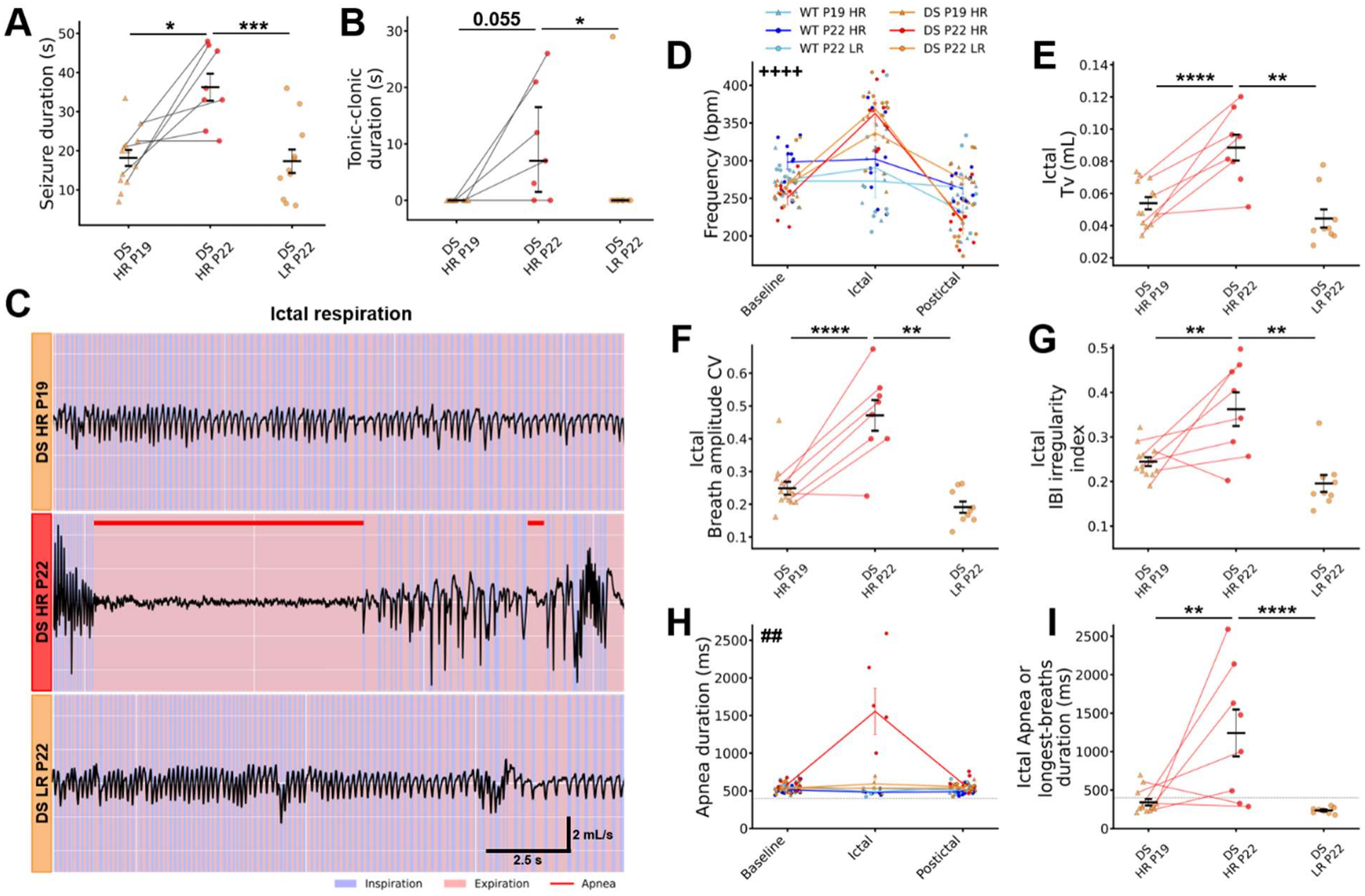
DS mice subjected to repeated seizure induction develop disordered ictal respiration and prolonged ictal apneas. **(A)** Seizure duration increased in HR DS mice from P19 to P22 (paired *t*-test, *p* = 0.017) and was greater in HR than LR DS mice at P22 (Welch’s *t*-test, *p* = 0.0009). **(B)** Tonic-clonic duration increased numerically in HR DS mice from P19 to P22 but did not reach statistical significance (paired *t*-test, *p* = 0.055). At P22, tonic-clonic duration was greater in HR than LR DS mice (Mann-Whitney *U* test, *p* = 0.035). **(C)** Representative ictal plethysmography traces from an HR DS mouse at P19 (top) and P22 (center), and an age- and genotype-matched LR DS mouse at P22 (bottom). Blue and peach shading identify inspiration and expiration, respectively; horizontal red bars identify detected apneas. Scale bars, 2.5 s and 2 mL/s. **(D)** Respiratory frequency across baseline, ictal, and postictal periods in DS mice and corresponding recording intervals in WT controls. At P22, respiratory frequency exhibited genotype-dependent changes across periods (generalized estimating equations [GEE], genotype × period interaction, *p* < 0.0001). **(E)** Ictal tidal volume (Tv) was greater in HR DS mice at P22 than at P19 (GEE, *p* < 0.0001) and greater than in LR DS mice at P22 (Welch’s *t*-test, *p* = 0.002). **(F)** Ictal breath amplitude CV was greater in HR DS mice at P22 than at P19 (GEE, *p* < 0.0001) and greater than in LR DS mice at P22 (Welch’s *t*-test, *p* = 0.001). **(G)** Ictal IBI irregularity index was greater in HR DS mice at P22 than at P19 (GEE, *p* = 0.002) and greater than in LR DS mice at P22 (Welch’s *t*-test, *p* = 0.008). **(H)** Detected apnea duration across baseline, ictal, and postictal periods in DS mice and corresponding recording intervals in WT controls. Sessions without detected apneas were omitted from the plot. Across-period analyses at P22 used the apnea or longest-breath duration endpoint, including sessions without detected apneas, and identified genotype × period (GEE, *p* = 0.016) and genotype × risk × period interactions (*p* = 0.004). **(I)** Ictal apnea or longest-breath duration, including all analyzed sessions. For sessions with detected apneas, the mean detected-apnea duration was used; for sessions without detected apneas, the mean duration of the longest min(10, *n*) accepted breaths was used, where *n* is the number of accepted breaths (**Table S1**). Ictal apnea or longest-breath duration was greater in HR DS mice at P22 than at P19 (GEE, adjusted *p* = 0.006) and greater than in LR DS mice at P22 (aligned rank transform contrasts [ART-C], adjusted *p* < 0.0001). Seizure-duration sample sizes in A were 13, 8, and 11, and tonic-clonic-duration sample sizes in B were 12, 7, and 10 for DS HR P19, DS HR P22, and DS LR P22, respectively. Points represent individual mice. Respiratory sample sizes were WT HR P19, *n* = 9; WT HR P22, *n* = 10; WT LR P22, *n* = 9; DS HR P19, *n* = 13; DS HR P22, *n* = 8; and DS LR P22, *n* = 9. (Note that for Panel H, the number of contributing mice varied by group and period.) Lines in A, B, E-G, and I connect paired recordings from the same mouse; lines in D and H connect group means across periods. Respiratory values are presented as mean ± SEM; behavioral values are presented as mean ± SEM or median [25th, 75th percentiles], as appropriate. Plus signs denote genotype × period interactions, hash signs denote genotype × risk × period interactions, and asterisks indicate the specified pairwise comparisons. One, two, three, or four repeated symbols indicate *p <* 0.05, 0.01, 0.001, or 0.0001, respectively. Across-period model results are Benjamini-Hochberg false discovery rate-adjusted; single-comparison DS ictal follow-up tests are reported without adjustment. Additional behavioral and respiratory measures and detailed statistical analyses are provided in **Tables S2-S3**.

We next quantified peri-ictal respiration within and across the same cohorts of mice (**Figure 2C**). Across all DS groups, respiratory frequency increased during seizures as inspiratory and expiratory times shortened. At P22, these changes differed from those in the corresponding recording intervals in heated WT controls (GEE genotype × period interactions: respiratory frequency, inspiratory time, and expiratory time, all *p <* 0.0001; **Figure 2D**; **Figure S2**; **Table S3**). However, the ictal respiratory pattern during the third evoked seizure otherwise differed markedly from that during the first evoked seizure: DS HR mice exhibited increased ictal tidal volume at P22 compared with P19 (0.088 ± 0.008 versus 0.054 ± 0.004 mL; GEE, *p* < 0.0001; **Figure 2E**), increased breath amplitude CV (0.471 ± 0.047 versus 0.249 ± 0.020; GEE, *p* < 0.0001; **Figure 2F**), and increased IBI irregularity index (0.362 ± 0.038 versus 0.244 ± 0.010; GEE, *p* = 0.002; **Figure 2G**). Ictal tidal volume, breath amplitude CV, and IBI irregularity index were also greater in HR than LR mice at P22 (*p* = 0.002, 0.001, and 0.008, respectively; **Figure 2E-G**; **Table S3**). Most notably, ictal apnea or longest-breath duration (for sessions without apneas) increased from 341.5 ± 42.5 ms at P19 to 1,242.6 ± 304.9 ms at P22 (GEE, *p* = 0.006) and was greater in HR than LR mice at P22 (236.7 ± 12.4 ms in LR mice; ART-C, *p* < 0.0001; **Figure 2H-I**).

Thus, DS mice in a cohort with increased short-term mortality (**Figure 1**) exhibited both (1) greater behavioral seizure severity and (2) disrupted ictal respiration, including prolonged ictal apneas during subsequent seizures (**Figure 2; Figure S3**). In a pooled analysis of HR DS mice recorded at P19, seizure threshold was surprisingly lower in mice that survived to P22 than in those that died before P22 (38.1 ± 0.4°C versus 39.9 ± 0.6°C; n = 15 and 9, respectively; Welch’s t-test, *p* = 0.0143; **Table S6**). Maximum Racine score, seizure duration, and respiratory parameters did not differ significantly between groups (**Tables S6-S7**).

We next sought to further characterize these ictal apneas that developed with repeated seizures. We observed that they were generally preceded by a stereotyped respiratory pattern of rapid, shallow breaths (**Figure 3A**). This same pattern immediately preceded terminal apneas during fatal seizures (**Figure S4**). To characterize this pattern, we analyzed breaths occurring within 1 second prior to the onset of all ictal apneas lasting ≥ 2 seconds in DS mice.

**Figure 3.**
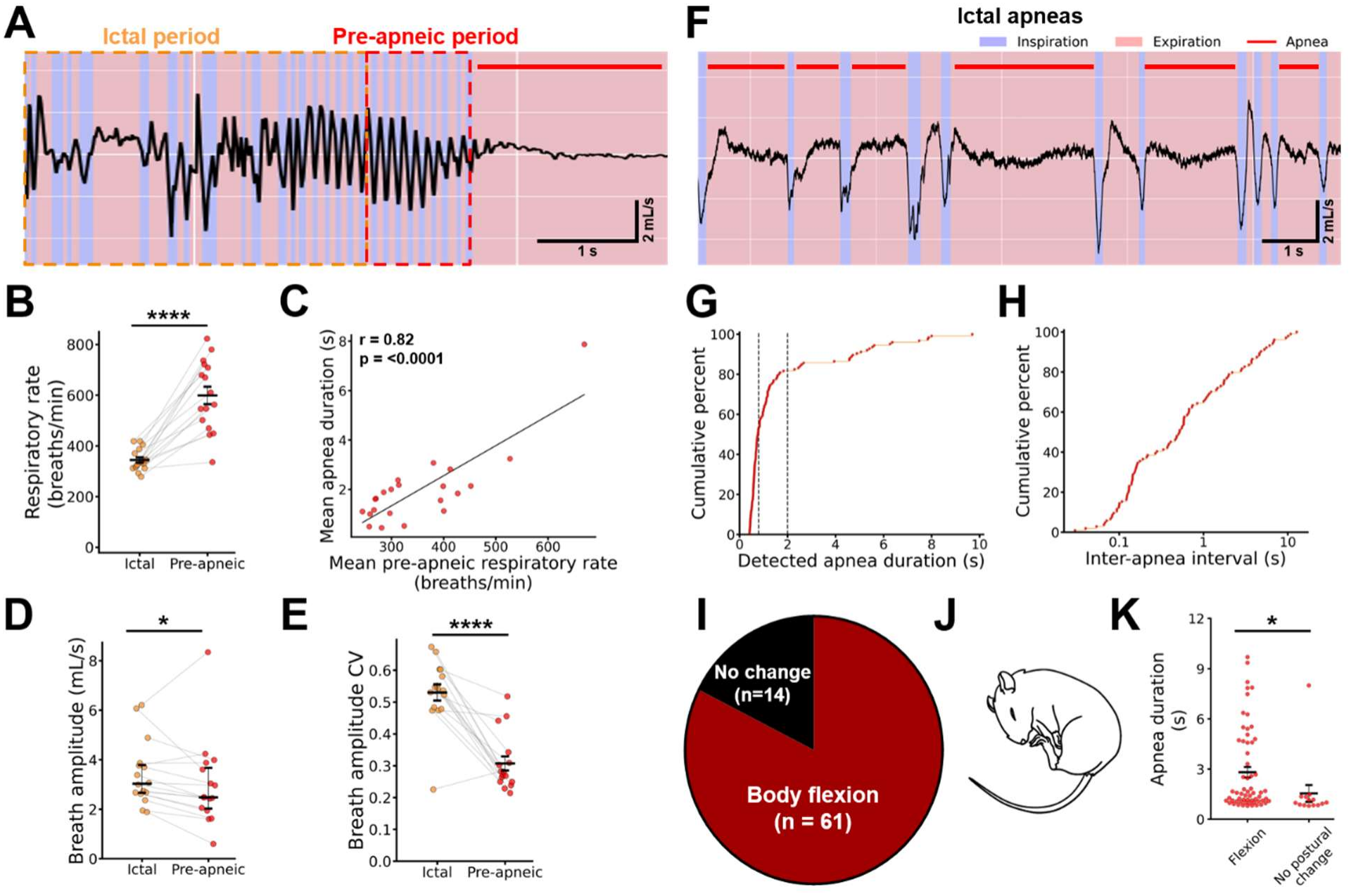
Physiologic and behavioral signatures of ictal apneas. **(A)** Representative ictal plethysmography trace illustrating a change in respiratory pattern immediately before a prolonged apnea. The orange dashed outline indicates the ictal period, including the pre-apneic window (red dashed outline), defined as the 1 second preceding apnea onset. **(B)** Respiratory frequency was higher during the pre-apneic period than during the entire ictal period (599.0 ± 34.7 versus 344.3 ± 10.9 breaths/min; *n* = 16 mice; two-sided paired *t*-test, *t*(15) = 7.91, *p* = 9.86 × 10⁻⁷). Values are mean ± SEM. Qualifying pre-apneic windows were pooled within each mouse. **(C)** Mean pre-apneic respiratory frequency was positively correlated with mean subsequent apnea duration across mice. Each point represents one mouse, with event-level measurements averaged within mouse (22 mice; 91 contributing matched events; one-sided Pearson correlation, r = 0.82, *p <* 0.0001). **(D)** Breath amplitude was lower during the pre-apneic period than during the entire ictal period (2.481 [2.024, 3.669] versus 3.029 [2.659, 3.786] mL/s; *n* = 16 mice; Wilcoxon signed-rank test, *p* = 0.0155). **(E)** Breath amplitude CV was lower during the pre-apneic period than during the entire ictal period (0.307 ± 0.022 versus 0.530 ± 0.025; *n* = 16 mice; paired *t*-test, *p* = 5.14 × 10^-6^). **(F)** Representative ictal plethysmography trace illustrating multiple apneas. Blue and peach shading identify inspiration and expiration, respectively; horizontal red bars identify detected apneas, as defined in **Table S1**. **(G)** Cumulative distribution of 126 detected ictal apneas from 22 recording sessions in 22 DS mice. Median apnea duration was 0.768 [0.586, 1.333] s. Dashed vertical lines indicate 800 ms and 2 s. The 23 apneas lasting ≥ 2 s (18.3%) occurred in 17 recording sessions from 17 mice; 16 mice had complete paired measurements for the pre-apneic comparisons. **(H)** Cumulative distribution of inter-apnea intervals (*n* = 104 intervals from 18 recording sessions in 18 mice), defined as the time from the end of one apnea to the onset of the next apnea within the same recording. The horizontal axis is logarithmic. **(I)** Behavioral posture during 75 video-analyzed ictal apneas lasting ≥ 800 ms from 27 recording sessions in 26 DS mice. Whole-body flexion was seen in 61 of 75 apneas (81.3%); 14 apneas (18.7%) occurred without a distinct postural change. **(J)** Cartoon depiction of whole-body flexion posture. **(K)** Flexion-associated apneas were longer than apneas without postural change (mean ± SEM, 2.810 ± 0.315 versus 1.544 ± 0.500 s; 61 apneas from 19 mice and 14 apneas from 8 mice, respectively; linear mixed-effects model of log-transformed duration, t(73) = 2.44, *p* = 0.0172). For panels B, D, and E, breaths from qualifying pre-apneic windows were pooled within each mouse. For panel C, matched event-level frequency and duration measurements were averaged within each mouse. For panels B, D, and E, lines connect paired observations from the same mouse. For panel C, the line shows the linear regression fit. For panel K, points represent individual apneas. Bars show mean ± SEM in panels B, E, and K and median [25th, 75th percentiles] in panel D. Comparisons were two-sided except the one-sided positive Pearson correlation in panel C. * *p <* 0.05, ** *p <* 0.01, *** *p <* 0.001, and **** *p <* 0.0001.

Compared with the entire ictal period, pre-apneic respiration was characterized by increased respiratory frequency (599.0 ± 34.7 versus 344.3 ± 10.9 breaths/min; *n* = 16 mice; paired *t*-test, *p* = 9.86 × 10^-7^; **Figure 3B**). Interestingly, pre-apneic respiratory frequency was highly correlated with subsequent mean apnea duration for a given mouse (one-sided Pearson correlation; n = 22 mice contributing 91 matched events; r = 0.82, *p <* 0.0001; **Figure 3C**). The pre-apneic respiration was also notable for decreased breath amplitude (median [25th, 75th percentiles], 2.481 [2.024, 3.669] versus 3.029 [2.659, 3.786] mL/s; *n* = 16 mice; Wilcoxon signed-rank test, *p* = 0.0155; **Figure 3D**), and reduced breath amplitude CV (0.307 ± 0.022 versus 0.530 ± 0.025; *n* = 16 mice; paired *t*-test, *p* = 5.14 × 10^-6^; **Figure 3E**).

We additionally noted that the prolonged apneas were variable in duration and tended to occur in clusters (e.g., **Figure 3F**). To quantify this, we examined the distributions of apnea durations and inter-apnea intervals within the HR DS mice at P22 (**Figure 3G-H**). Among 126 detected apneas, median duration was 0.768 [0.586, 1.333] s, and 23 (18.3%) lasted ≥ 2 s. Apneas frequently occurred in close succession, with 64.4% (67/104) of inter-apnea intervals lasting ≤ 1 s. These observations indicate that mean apnea duration alone likely underestimates the physiologic burden of these ictal apneas.

We next examined whether prolonged ictal apneas were associated with any evident behavioral signature. We analyzed 75 ictal apneas from 27 recording sessions in 26 DS mice by video and found that 61 (81.3%) were accompanied by whole-body flexion, including retraction of the hindlimbs toward the body, whereas 14 (18.7%) lacked a distinct postural change (**Figure 3I-J**). Flexion-associated apneas were longer than those without postural change (mean ± SEM, 2.810 ± 0.315 versus 1.544 ± 0.500 s; linear mixed-effects model of log-transformed duration, t(73) = 2.44, *p* = 0.0172; **Figure 3K**). Mice exhibiting whole-body flexion also had longer seizure durations (46.5 [42.0, 56.0] versus 31.0 [22.5, 33.0] s; n = 19 and 7 mice, respectively; U = 6.5, *p* < 0.0001) and tonic-clonic durations (25.0 [9.5, 32.5] versus 0.0 [0.0, 7.0] s; *n = 17 and 7 mice, respectively; U = 17.5, p = 0.0052*). Together, these observations associate whole-body flexion during ictal apneas with longer apneas and greater behavioral seizure severity, consistent with reports of apnea and tonic posturing across multiple models of seizure-related mortality (Brodovskaya et al., 2023; Garcia DuBar et al., 2026).

### Increased peri-ictal brainstem activation in high-risk DS mice

Given the profound differences in ictal respiration observed during the first versus third evoked seizure, we hypothesized that these seizures differentially engage brain regions involved in respiratory control. To test this, all mice were perfused after the final seizure induction at P22, and brain tissue was immunostained for c-Fos, an indirect marker of neuronal activation (Herrera and Robertson, 1996).

HR DS mice exhibited a diffuse increase in c-Fos immunostaining throughout multiple brainstem levels (**Figure 4A**), and across multiple regions known to regulate respiration, including the PAG, MRN, and NTS (**Figure 4B-D**). Surprisingly, this pattern did not extend to the canonical regions known to be involved in hyperthermic seizures in the DS model: within the DG, c-Fos-positive cell density was in fact lower in HR mice (**Figure S5A**), and no significant group difference was detected in S1 (**Figure S5B**). Together, these findings suggest that high-risk seizures are associated with preferentially increased peri-ictal activation of brainstem regions – including those that control respiration – rather than a uniform increase.

**Figure 4.**
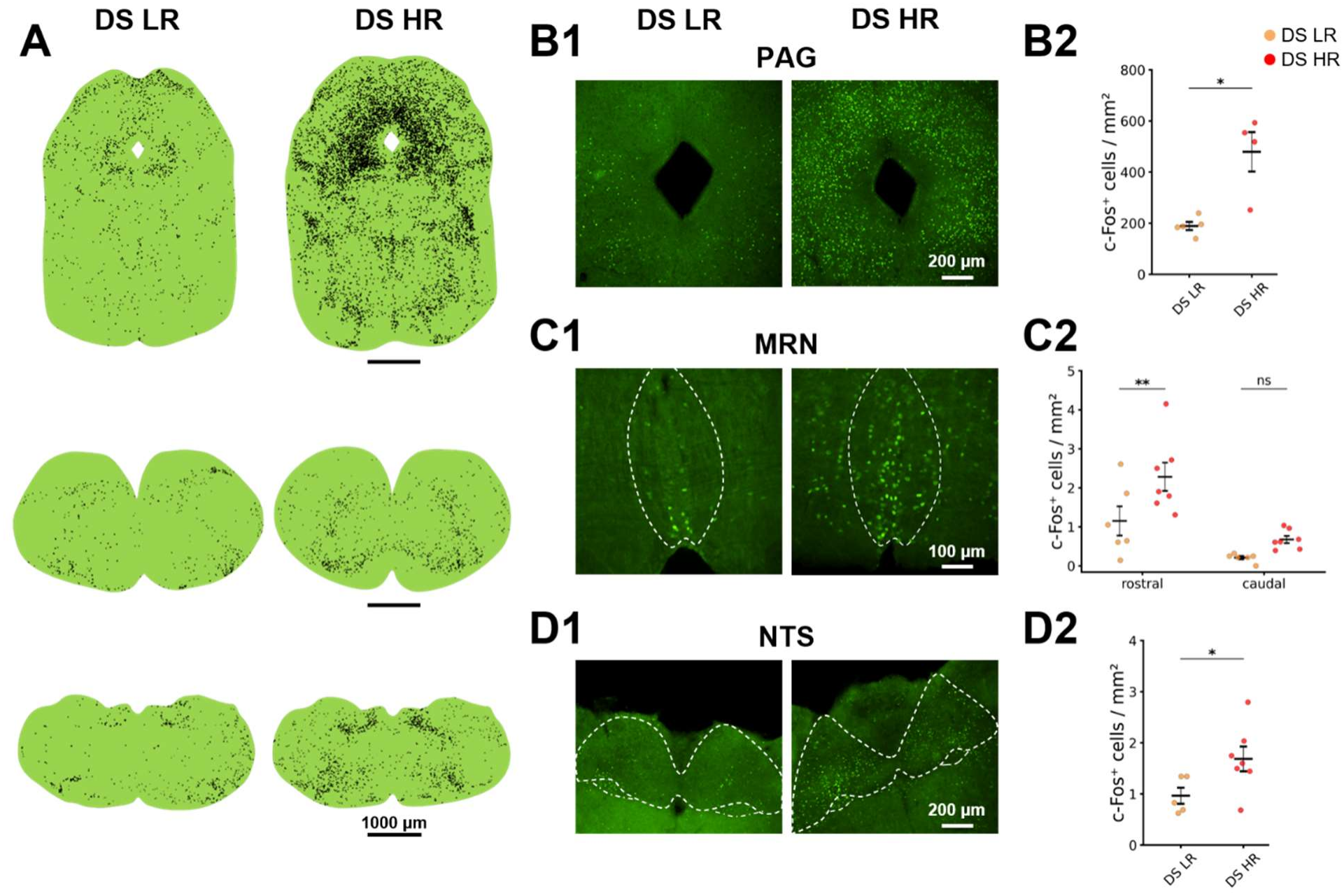
HR DS mice exhibit greater brainstem c-Fos expression than LR DS mice following hyperthermia-induced seizures. Brainstem c-Fos immunostaining was compared between LR and HR DS mice perfused after a hyperthermia-induced seizure at P22. **(A)** Representative low-magnification masked images of sections through midbrain to pons containing PAG and rostral MRN (top), medullary hindbrain containing caudal MRN (middle), and the NTS (bottom) from an LR mouse (left) and an HR mouse (right), illustrating the distribution of c-Fos expression. Representative images of the PAG **(B1)**, MRN **(C1)**, and NTS **(D1)** are shown alongside quantification of c-Fos-positive cell density (cells/mm²) in each region (**B2-D2**). **(B2)** c-Fos+ cell density in the PAG was higher in HR than LR mice (LR, 189.3 ± 15.89; HR, 479.4 ± 77.35 cells/mm²; *p* = 0.0304, two-tailed unpaired Welch’s *t* test). **(C2)** MRN cell densities were analyzed using two-way repeated-measures analysis of variance, followed by uncorrected Fisher’s least significant difference comparisons. An overall group effect was detected (*F*(1, 11) = 7.172, *p* = 0.0215). Cell density was higher in HR mice in rostral MRN (LR, 1.151 ± 0.374; HR, 2.282 ± 0.363 cells/mm²; *p* = 0.0067), but the difference in caudal MRN was not significant (LR, 0.208 ± 0.045; HR, 0.675 ± 0.093 cells/mm²; *p* = 0.2300). **(D2)** c-Fos+ cell density in the NTS was higher in HR than LR mice (LR, 0.9650 ± 0.1575; HR, 1.686 ± 0.2422 cells/mm²; *p* = 0.0472, two-tailed unpaired *t* test). Each point in **B2-D2** represents one mouse, with cell densities averaged across sampled sections. Sample sizes (*n*, LR/HR) were: PAG, 5/4; MRN rostral and caudal, 6/7 each; and NTS, 5/7. Values and summary bars indicate mean ± standard error of the mean (SEM). * *p <* 0.05, ** *p <* 0.01.

### Fenfluramine treatment rescues ictal apneas without reducing seizure severity

Fenfluramine (FFA) is a nonselective enhancer of serotonin signaling approved as an antiseizure medication for DS (Lagae et al., 2019). FFA has been shown to reduce spontaneous mortality in juvenile seizure-primed DS mice (Guo et al., 2024) and to reduce seizure severity and block seizure-induced respiratory arrest (S-IRA) in DBA/1 mice (Tupal and Faingold, 2019). However, it remains unclear whether improved survival in FFA-treated DS mice is due to an antiseizure effect and/or a direct anti-apneic effect of the drug.

To test this, we chronically administered FFA (DS FFA; 10 mg/kg) or VEH (DS VEH) twice daily from the evening of P18 through P22. All mice underwent the HR paradigm (hyperthermia at P19, P21, and P22), with respiratory recordings at P19 and P22 again enabling within-subject comparisons (**Figure 5A**). Chronic FFA treatment significantly improved survival through P22 (100% versus 62.5% survival; log-rank test, χ²(1) = 5.449, *p* = 0.0196; **Figure 5B**), consistent with prior reports (Guo et al., 2024). Despite this survival benefit, FFA surprisingly did not significantly alter seizure threshold temperature (mixed ANOVA, treatment effect, *p* = 0.891), seizure duration (*p* = 0.571), or tonic-clonic duration (ART analysis, treatment effect, *p* = 0.104). Seizure duration and tonic-clonic duration increased from P19 to P22 in both treatment groups (age effects, both *p* < 0.0001), without a significant treatment effect or treatment × age interaction (*p* = 0.820 and *p* = 0.104, respectively; **Figure 5C-D**; **Table S8**).

**Figure 5.**
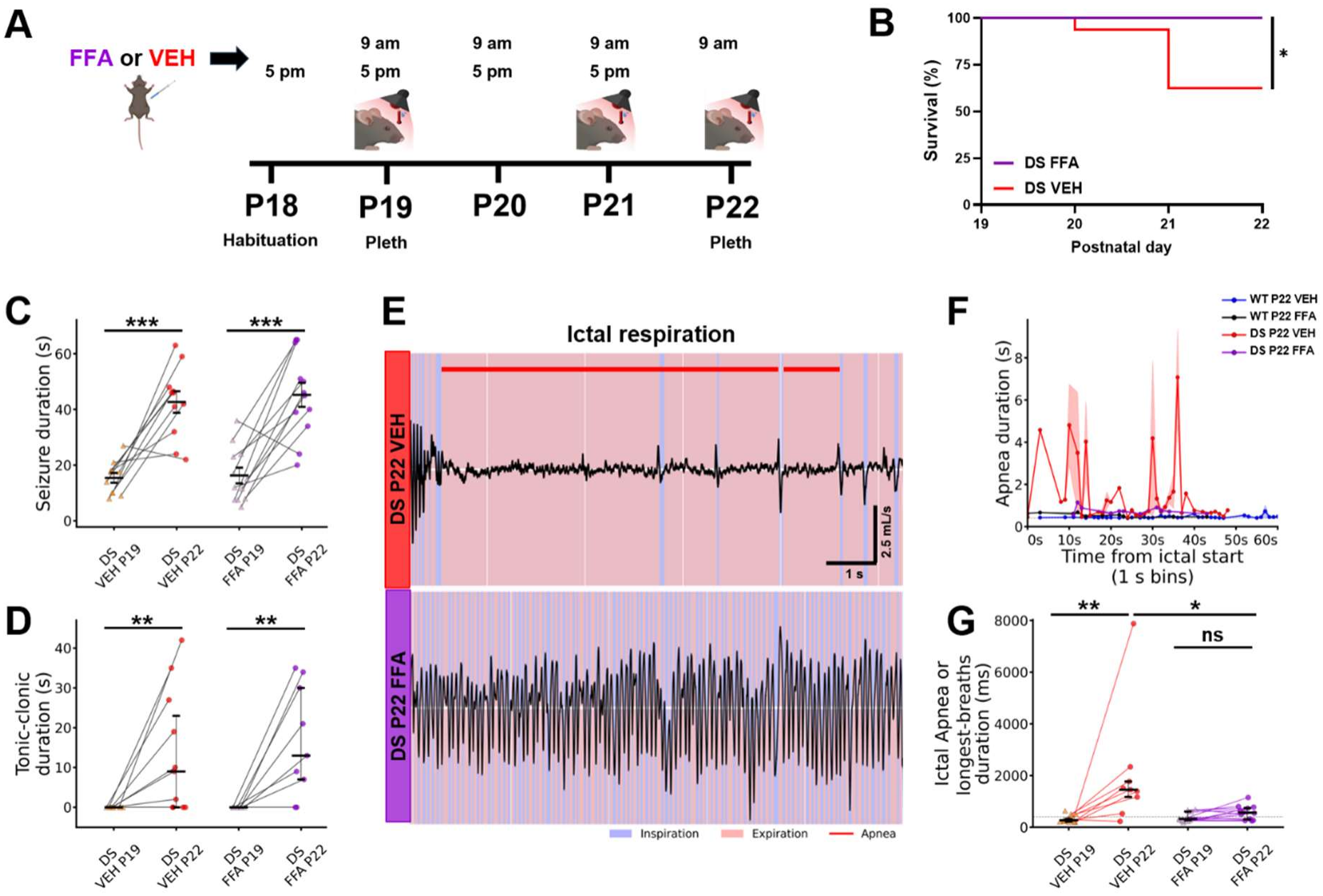
Chronic FFA treatment markedly reduces prolonged ictal apneas despite unchanged seizure severity. **(A)** Experimental design. Mice received intraperitoneal injections of FFA (10 mg/kg) or VEH twice daily, beginning on the evening of P18 and ending on the morning of P22. All mice underwent the HR seizure-induction protocol, with heating at P19, P21, and P22 and plethysmography recordings at P19 and P22. **(B)** Kaplan-Meier survival curves for DS mice receiving chronic FFA or VEH treatment during the HR seizure-induction protocol. No deaths occurred in FFA-treated mice (0/12), compared with 6/16 VEH-treated mice during follow-up through P22. FFA treatment significantly improved survival (log-rank [Mantel-Cox] test, χ²(1) = 5.449, *p =* 0.0196). * *p* < 0.05. **(C)** Seizure duration increased from P19 to P22 (mixed analysis of variance [ANOVA], age effect, *p* < 0.0001), with no significant treatment effect (*p =* 0.571) or treatment × age interaction (*p =* 0.820). Within-group P19-P22 comparisons were significant for both VEH- and FFA-treated DS mice (paired *t*-tests, adjusted *p =* 0.0007 for each comparison). **(D)** Tonic-clonic duration increased from P19 to P22 (aligned rank transform [ART] analysis, age effect, *p* < 0.0001), with no significant treatment effect or treatment × age interaction (*p =* 0.104 for each). Within-group age comparisons were significant for VEH-treated mice (aligned rank transform contrasts [ART-C], adjusted *p =* 0.002) and FFA-treated mice (ART-C, adjusted *p =* 0.001). **(E)** Representative ictal plethysmography traces from VEH-treated (top) and FFA-treated (bottom) HR DS mice at P22. Blue and peach shading identify inspiration and expiration, respectively; horizontal red bars identify detected apneas. Scale bars, 1 s and 2.5 mL/s. **(F)** Ictal apnea durations plotted in 1 s bins relative to ictal onset for P22 groups, illustrating prolonged apneas in VEH-treated DS mice compared with FFA-treated DS mice and WT controls. **(G)** Ictal apnea or longest-breath duration increased from P19 to P22 in VEH-treated DS mice (Wilcoxon signed-rank test, *p =* 0.008), whereas the age comparison was not significant in FFA-treated DS mice (paired *t*-test, *p =* 0.090). When no apnea was detected, the mean of the longest min(10, *n*) breath-cycle durations was used, where *n* is the number of breaths (**Table S1**). At P22, ictal apnea or longest-breath duration was lower in FFA-treated than VEH-treated DS mice (565.6 ± 79.0 versus 2,026.8 ± 760.4 ms; ART-C, Benjamini-Hochberg-adjusted *p =* 0.021). P22 ictal ART analysis identified significant genotype (*p* < 0.0001), treatment (*p =* 0.001), and genotype × treatment effects (*p =* 0.0002). P22 respiratory sample sizes were WT VEH, *n* = 8; WT FFA, *n* = 7; DS VEH, *n* = 9; and DS FFA, *n* = 12. Seizure-duration sample sizes in (C) were 11, 11, 12, and 12, and tonic-clonic-duration sample sizes in (D) were 11, 11, 9, and 9 for DS VEH P19, DS VEH P22, DS FFA P19, and DS FFA P22, respectively. Points in individual-value plots represent mice; connecting lines identify paired recordings from the same mouse. Values are presented as mean ± SEM for normally distributed data and median [25th, 75th percentiles] for non-normally distributed data. Asterisks indicate the specified comparisons: * *p* < 0.05, ** *p* < 0.01, *** *p* < 0.001, and **** *p* < 0.0001. Additional behavioral and respiratory measures and detailed statistical analyses are provided in **Tables S8-S9**.

Because FFA has established anticonvulsant properties in other models (Qian et al., 2026; Sourbron et al., 2017) and human DS patients (Lagae et al., 2019; Nabbout et al., 2026), we further evaluated this surprising negative result using additional seizure paradigms in the DS mouse model. FFA (17 and 30 mg/kg) reduced Racine scores in WT mice subjected to 6-Hz stimulation (Dunnett-adjusted *p* < 0.0001 and *p* = 0.0124, respectively), but not in DS mice. In fact, FFA (at 30 mg/kg) increased Racine scores in DS mice (adjusted *p* < 0.0001; genotype × dose interaction, *p* < 0.0001; **Figure S6A**). FFA (17 mg/kg) also did not significantly alter latency to bilateral tonic-clonic seizures following PTZ administration in either WT or DS mice (log-rank tests, *p* = 0.4897 and *p* = 0.8350, respectively; **Figure S6B**). Finally, continuous EEG recordings in DS mice – 2 weeks each of baseline, FFA treatment, and washout – revealed no significant difference in spontaneous seizure frequency across phases (repeated-measures ANOVA, *p* = 0.5673; **Figure S6C**). Mean seizure duration differed across phases (repeated-measures ANOVA, *p* = 0.0256), but neither FFA treatment nor washout differed significantly from baseline (Dunnett-adjusted *p* = 0.0893 and *p* = 0.0695, respectively; **Figure S6D**).

Despite the surprising absence of a detectable antiseizure benefit in these experiments, chronic FFA treatment markedly attenuated prolonged ictal apneas during hyperthermic seizures (**Figure 5E**). Whereas ictal apnea or longest-breath duration increased as expected from P19 to P22 in VEH-treated DS mice (Wilcoxon signed-rank test, *p* = 0.008), the corresponding age comparison was not significant in FFA-treated mice (paired *t*-test, *p* = 0.090). At P22, FFA-treated DS mice exhibited substantially shorter ictal apnea or longest-breath durations than VEH-treated mice (565.6 ± 79.0 versus 2,026.8 ± 760.4 ms; ART-C, *p* = 0.021), despite persistent severe behavioral seizures (**Figure 5F-G**; **Figure S7**; **Table S9**). Interestingly, this rescue was selective for apnea; other ictal respiratory metrics that distinguished the DS HR P22 cohort (**Figure 2E-G**) were comparable between FFA- and VEH-treated DS mice (**Table S9**).

Because chronic FFA was administered through the HR protocol (**Figure 5A**), we next asked whether acute administration of a single FFA dose would be sufficient to attenuate ictal apneas. To test this, P22 mice were treated with FFA (DS FFA, 20 mg/kg) or VEH (DS VEH) 45-60 minutes prior to seizure induction (**Figure 6A**). Acute FFA again had no significant impact on hyperthermic seizure susceptibility or severity (**Figure 6B-C; Table S10**). Nevertheless, acute FFA markedly reduced ictal apnea or longest-breath duration (546.5 ± 36.2 versus 1,653.6 ± 232.7 ms in VEH-treated DS mice; ART-C, *p* = 0.030; **Figure 6D-F**; **Table S11**), reproducing the respiratory benefit observed with chronic treatment (**Figure S8**).

**Figure 6.**
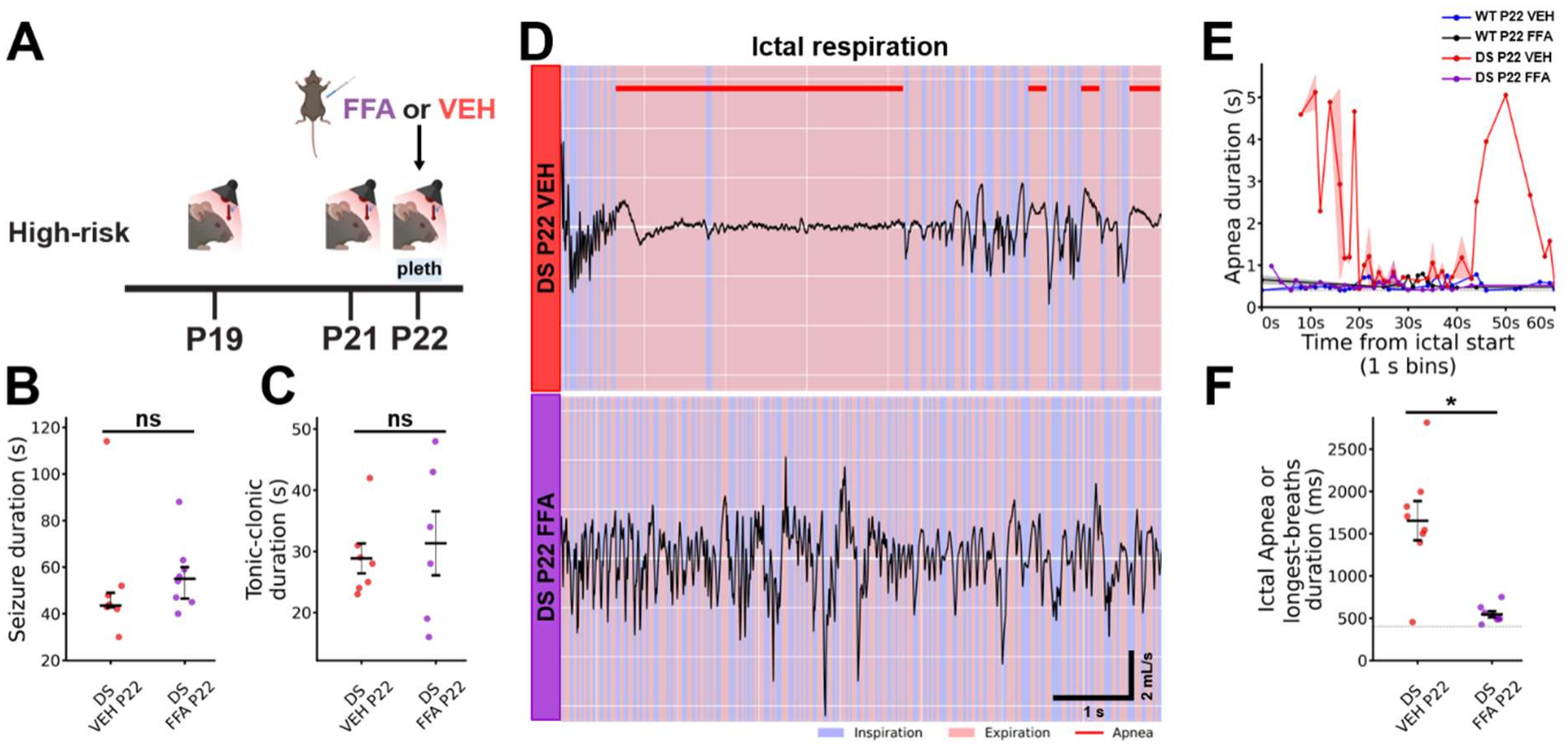
Acute FFA administration recapitulates the marked reduction in prolonged ictal apneas seen with chronic dosing, without reducing seizure severity. **(A)** Experimental design. All mice underwent the HR seizure-induction protocol, with heating at P19, P21, and P22. Plethysmography recordings were performed at P22 only, following a single injection of FFA (20 mg/kg) or VEH administered 45-60 minutes prior to seizure induction. **(B)** Seizure duration did not differ significantly between FFA- and VEH-treated DS mice (Mann-Whitney *U* test, *p =* 0.156). **(C)** Tonic-clonic duration did not differ significantly between treatment groups (VEH, *n* = 7; FFA, *n* = 6; Welch’s *t*-test, *p =* 0.680). **(D)** Representative ictal plethysmography traces from VEH-treated (top) and acutely FFA-treated (bottom) HR DS mice at P22. Blue and peach shading identify inspiration and expiration, respectively; horizontal red bars identify detected apneas. Scale bars, 1 s and 2 mL/s. **(E)** Ictal apnea durations plotted in 1 s bins relative to ictal onset for P22 groups, illustrating prolonged apneas in VEH-treated DS mice compared with FFA-treated DS mice and WT controls. **(F)** Acute FFA administration markedly reduced ictal apnea or longest-breath duration in DS mice (546.5 ± 36.2 versus 1,653.6 ± 232.7 ms in VEH-treated mice; aligned rank transform contrasts [ART-C], Benjamini-Hochberg-adjusted *p =* 0.030). P22 ictal aligned rank transform (ART) analysis identified significant genotype, treatment, and genotype × treatment effects (all *p* < 0.0001). Sample sizes were *n =* 8 mice per treatment group for seizure duration in B and *n* = 7 VEH-treated and *n* = 6 FFA-treated mice for tonic-clonic duration in C. Respiratory sample sizes were WT VEH, *n* = 11; WT FFA, *n* = 9; DS VEH, *n* = 8; and DS FFA, *n* = 8. Points in B, C, and F represent individual mice. Seizure duration in B is presented as median [25th, 75th percentiles]; tonic-clonic duration in C and apnea or longest-breath duration in F are presented as mean ± SEM. In F, sessions without detected apneas are represented by the mean duration of the longest min(10, *n*) accepted breaths, where *n* is the number of breaths. The asterisk indicates the DS VEH-FFA comparison, * *p* < 0.05; ns, not significant. Additional behavioral and respiratory measures and detailed statistical analyses are provided in **Tables S10-S11**.

Together, these findings demonstrate that both chronic and acute FFA treatment markedly attenuated the prolonged ictal apneas that are a typical signature of HR DS mice (**Figures 5-6**). Notably, this respiratory benefit occurred without a detectable rescue of the seizure phenotype (**Figure S7-8**), supporting a pharmacological dissociation between ictal respiratory dysfunction and seizure severity.

## DISCUSSION

Whether recurrent seizures simply increase the number of opportunities for SUDEP or also alter vulnerability during subsequent events has important therapeutic implications. Here, repeated seizure induction was associated with increased short-term mortality and the emergence of prolonged ictal apneas in a mouse model of Dravet syndrome. Both acute and chronic FFA treatment attenuated these apneas without a detectable reduction in measured seizure severity, and chronic treatment improved survival. These findings support a model in which seizure history shapes respiratory vulnerability and identify a therapeutic opportunity beyond seizure suppression.

The occurrence and frequency of convulsive seizures are major clinical risk factors for SUDEP (Hesdorffer et al., 2011; Ochoa-Urrea et al., 2025; Sveinsson et al., 2020). This association may reflect a simple aggregation of a fixed risk per seizure, seizure-induced physiological changes that increase susceptibility to a fatal event, or a combination of both. Distinguishing these possibilities could identify SUDEP interventions and therapies particularly when complete seizure control is not possible.

We found that repeated seizure induction increased mortality and seizure severity in juvenile DS mice (**Figures 1A-B and 2A-B**), consistent with studies showing that early-life seizures exacerbate the DS phenotype, including reduced seizure threshold, increased spontaneous seizure frequency, and worsened cognitive and behavioral outcomes (Cipolat et al., 2027; Dutton et al., 2017; Hawkins et al., 2017; Salgueiro-Pereira et al., 2019). However, increased mortality after repeated seizure induction alone could still reflect cumulative exposure rather than a change in the response to each seizure. An advantage of this experimental design is that it enabled comparisons both across successive seizures within mice (HR P19 versus HR P22) and between age- and genotype-matched mice with different seizure histories (LR versus HR P22) (**Figure 1C-E**).

Using this experimental platform, we found that prior seizure exposure is associated with striking changes to the subsequent ictal respiratory response (**Figure 2**) and peri-ictal brainstem activation profile (**Figure 4**) in the DS model. HR DS mice exhibited greater respiratory irregularity (amplitude and inter-breath-interval), increased tidal volume, and profound ictal apneas during the third seizure compared with their initial seizure and with age-matched DS LR mice (**Figure 2**). c-Fos immunostaining was increased across multiple central respiratory regions (**Figure 4**) – but not in the examined forebrain regions (**Figure S5**) – within the same animals. It remains unclear whether this low-to-high-risk evolution reflects seizure-evoked changes in gene expression (Hawkins et al., 2019), synaptic plasticity (Brodovskaya et al., 2023), neuroinflammation (Osmani et al., 2024; Zhou et al., 2024), or propensity for spreading depolarization (Aiba and Noebels, 2015; Jansen et al., 2024, 2019; Loonen et al., 2019) within the brainstem. Future experiments will combine electrophysiology and molecular profiling in anatomically defined respiratory regions to identify these changes, which may represent targets to reduce seizure-evoked accumulation of mortality risk.

Our findings complement prior work demonstrating that repeated rapid hippocampal kindling or PTZ administration exacerbates seizure-associated respiratory outcomes including ictal apneas and increases mortality (Brodovskaya et al., 2023; Garcia DuBar et al., 2026). Our work meaningfully adds to these studies given our use of a genetic epilepsy model of a clinical epilepsy syndrome with high SUDEP rates, our comparison both within individual mice and across genotype-matched littermates with short-term divergence of spontaneous mortality (**Figure 1**), and the comprehensive nature of our respiratory profiling.

We note several limitations of our HR/LR comparisons. First, moving the endpoint to P22 reduced attrition but did not eliminate survivor selection, as some HR mice died prior to P22. Second, although we identified significant differences in both short-term mortality (**Figure 1**) and ictal respiration (**Figure 2**) between HR and LR groups, our experimental design was not conducive to identifying signatures of mortality risk on a per-mouse basis. At P19, mice that subsequently died before P22 had in fact a higher seizure threshold than those that survived to P22, and we did not detect significant differences in maximum Racine score, seizure duration, or respiratory parameters (**Tables S6-S7**). We did not perform plethysmography during the second seizure (at P21) or track survival beyond the third seizure (at P22). Follow-up studies could incorporate these analyses as well as interictal measurements of the hypercapnic ventilatory response (HCVR) across timepoints. Third, previous work suggests that early hyperthermia exposure increases subsequent spontaneous seizure frequency (Hawkins et al., 2017; Salgueiro-Pereira et al., 2019), so it is likely that our HR mice experienced a higher burden of spontaneous seizures relative to their LR counterparts. Future use of home-cage monitoring will clarify the extent to which each animal’s spontaneous seizure burden contributes to its change in ictal respiratory pattern. Finally, we restricted our hyperthermia experiments to mice at P19-P22; it remains unclear whether a similar deterioration of ictal respiration will occur with recurrent seizures in adult mice, or whether there exists a vulnerable developmental window within which seizures more profoundly impact the function of the respiratory brainstem circuitry.

We additionally observed that prolonged apneas were preceded by rapid, shallow breaths with reduced variability in amplitude (**Figure 3A-E**). This sequence resembles the tachypnea preceding terminal apneas in a *DEPDC5*-related epilepsy model (Kao et al., 2023) and in human cases, as described in MORTEMUS (Ryvlin et al., 2013). Intriguingly, pre-apneic respiratory rate was highly positively correlated with subsequent apnea duration (**Figure 3C**). Additional studies are needed to determine where this transition arises within the respiratory network and whether it reflects a compensatory attempt to maintain ventilation or an early pathological change within central respiratory networks that then progresses to apnea.

Prolonged but nonfatal ictal apneas also frequently coincided with whole-body flexion, contrasting with the hyperextended posture typically described during fatal events (Brodovskaya et al., 2023; Garcia DuBar et al., 2026) (**Figure 3I-K**). Tonic flexion may accompany a nonfatal or compensatory response rather than the terminal motor pattern associated with respiratory arrest. Alternatively, flexion may reflect tonic contraction of respiratory muscles that restricts breathing and contributes to apnea. Respiratory effort and muscle activity recordings will be needed to distinguish whether this posture contributes to apnea, reflects the same underlying seizure state, or accompanies an attempt to recover breathing.

Having identified this respiratory vulnerability, a crucial question from a clinical standpoint is whether it can be modified. Prior literature supports FFA as a compelling candidate drug to test this possibility: FFA has been shown to prevent seizure-induced respiratory arrest in DBA/1 mice (Tupal and Faingold, 2019) and to reverse postictal impairment of HCVR in a subset of DS mice (Teran et al., 2023). FFA also significantly reduced spontaneous seizure-associated mortality in DS mice (Guo et al., 2024) and lowered observed mortality in a clinical study of persons with DS (Cross et al., 2021). However, from these studies it remains unclear whether the survival benefit in DS derives from seizure reduction versus a direct rescue of seizure-associated respiratory dysfunction independent of seizure control.

Our data strongly support the conclusion that FFA treatment protects against ictal apneas. We observed that chronic FFA markedly attenuated prolonged ictal apneas, while also preventing death in all treated animals (**Figure 5**; **Table S9**). Acute FFA reproduced the apnea attenuation (**Figure 6; Table S11**), demonstrating that prolonged treatment is not required for the observed respiratory benefit. Strikingly, both results were observed absent any detectable improvement in measured seizure outcomes (**Figures 5-6; Table S8, S10**). This result is surprising given FFA’s antiseizure efficacy in patients with DS (Nabbout et al., 2026; Surdi et al., 2026). However, our negative finding within this model is strengthened by consistent results across experimental paradigms, mouse ages, and FFA dosing regimens (**Figure S6**).

Why does FFA prevent apneas? Serotonergic neurotransmission promotes respiration through a combined effect of increased arousal (mediated by projections from the dorsal raphe) and increased drive to respiratory centers and motor neurons (mediated by projections from the medullary raphe) (e.g. (Buchanan and Richerson, 2010; Depuy et al., 2011; Hodges and Richerson, 2010; Kaur et al., 2020)). Accordingly, serotonin depletion increases peri-ictal mortality in DS mice (Teran et al., 2023) whereas measures that increase serotonergic neurotransmission reduce seizure-associated respiratory arrest and mortality (e.g., (Petrucci et al., 2024; Zhang et al., 2016)). Notably, the endogenous serotonin system, and its response to serotonin agonism, may be altered in DS (Hatini and Commons, 2019).

Serotonergic enhancement is not a uniform intervention, as activation of different receptor subtypes has different effects (e.g. (Pan et al., 2024; Tupal and Faingold, 2021)). FFA also has non-serotonergic effects including induction of noradrenaline release (Rothman et al., 2003), which may be contributory: in an *Scn8a* mouse model, seizure-induced death was prevented by adrenergic receptor activation, while adrenergic receptor inhibition increased mortality following audiogenic seizures (Wengert et al., 2021). Follow-up experiments will screen selective agonists, to identify additional candidate anti-apneic therapeutics, as well as selective antagonists dosed in combination with FFA, to test necessity for FFA protection.

In summary, our findings support a dynamic model of seizure-associated vulnerability in which (1) recurrent seizures are accompanied by increasingly disrupted ictal respiration, and (2) respiratory dysfunction represents a modifiable component of mortality risk that can be targeted independently from seizure control.

## AUTHOR CONTRIBUTIONS

KMSC, ESL, and JM conceptualized the study. KMSC, YD, KA, AH, AE, JCW, ESL, and JM developed the methodology. KMSC, NE, KA, RS, ES, AH, FA, ML, XZ, KG, SA, AN, JB, and JCW performed the investigation. KMSC, YD, NE, ES, AH, SA, JCW, and JM conducted formal analyses. YD developed the software. KMSC, YD, NE, ES, JCW, and JM curated the data. All authors contributed to validation. KMSC, YD, NE, ES, SA, JCW, and JM prepared the visualizations. KMSC, YD, JCW, and JM wrote the original draft, and all authors reviewed and edited the manuscript. AE, ESL, and JM supervised the research, acquired funding, and provided resources. KMSC and JM administered the project.

## Supporting information

Santiago_Colon_2026_bioRxiv_supplement

## ACKNOWLEDGMENTS

We thank all members of the Mattis laboratory, as well as Dr. Lori Isom and the Isom laboratory members, for helpful discussions and suggestions. Additionally, we thank the members of the Levitt laboratory who provided technical support for the plethysmography experiments. Research reported in this publication was supported by the National Institute of Neurological Disorders and Stroke (NINDS) of the National Institutes of Health (NIH) under Award Number K08 NS121464 (JM), and R01 NS143722-01 (JM), by the National Institute of General Medical Sciences (NIGMS) under award number T32GM140223 (KMSC), by the National Heart, Lung, and Blood Institute (NHLBI) under award number R01 HL174547 (ESL), and by the National Science Foundation (NSF) under Award Number DGE 2241144 (KMSC). The content is solely the responsibility of the authors and does not necessarily represent the official views of the NIH. Additional support was obtained from a Kenneth Eisenberg Emerging Scholar award from the Taubman Institute at the University of Michigan (JM), the Research Scouts award from the University of Michigan Medical School (JM), and the Ann Arbor Veterans Affairs Healthcare System (JM).

