## Supplementary material for "Beyond seizure control: Fenfluramine attenuates recurrent seizure-associated apneas without reducing seizure severity in Dravet syndrome mice": Santiago_Colon_2026_bioRxiv_supplement

### SUPPLEMENTAL FIGURES

#### Figure S1. Sex-stratified survival following repeated hyperthermia-induced seizures in DS mice.

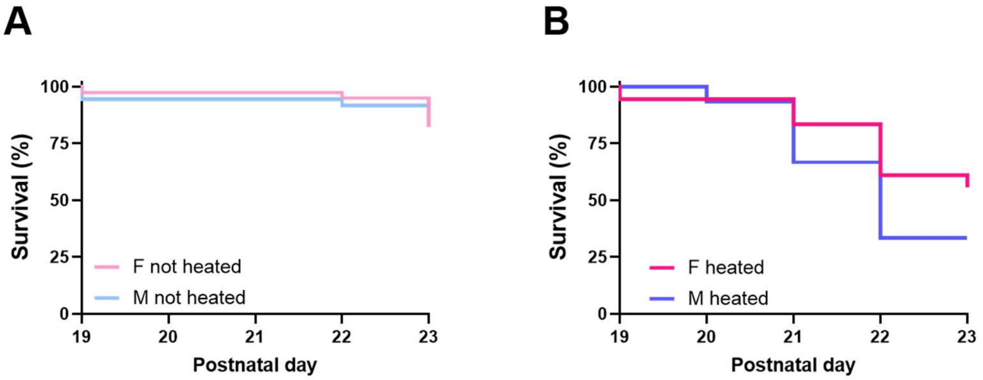


Kaplan-Meier survival curves stratified by sex for non-heated **(A)** and heated **(B)** DS mice. (Mice without recorded sex were excluded from sex-stratified analyses.) Heated mice underwent hyperthermia-induced seizure induction at P19, P21, and P23. **(A)** Survival did not differ significantly between non-heated females ($n = 39$; 7 deaths) and males ($n = 36$; 4 deaths; log-rank [Mantel-Cox] test, $\chi^2(1) = 0.5645$, $p = 0.4525$). **(B)** Survival did not differ significantly between heated females ($n = 18$; 8 deaths) and males ($n = 15$; 10 deaths; log-rank test, $\chi^2(1) = 1.777$, $p = 0.1825$).

### Figure S2. Inspiratory and expiratory shortening underlies faster ictal breathing in DS mice.

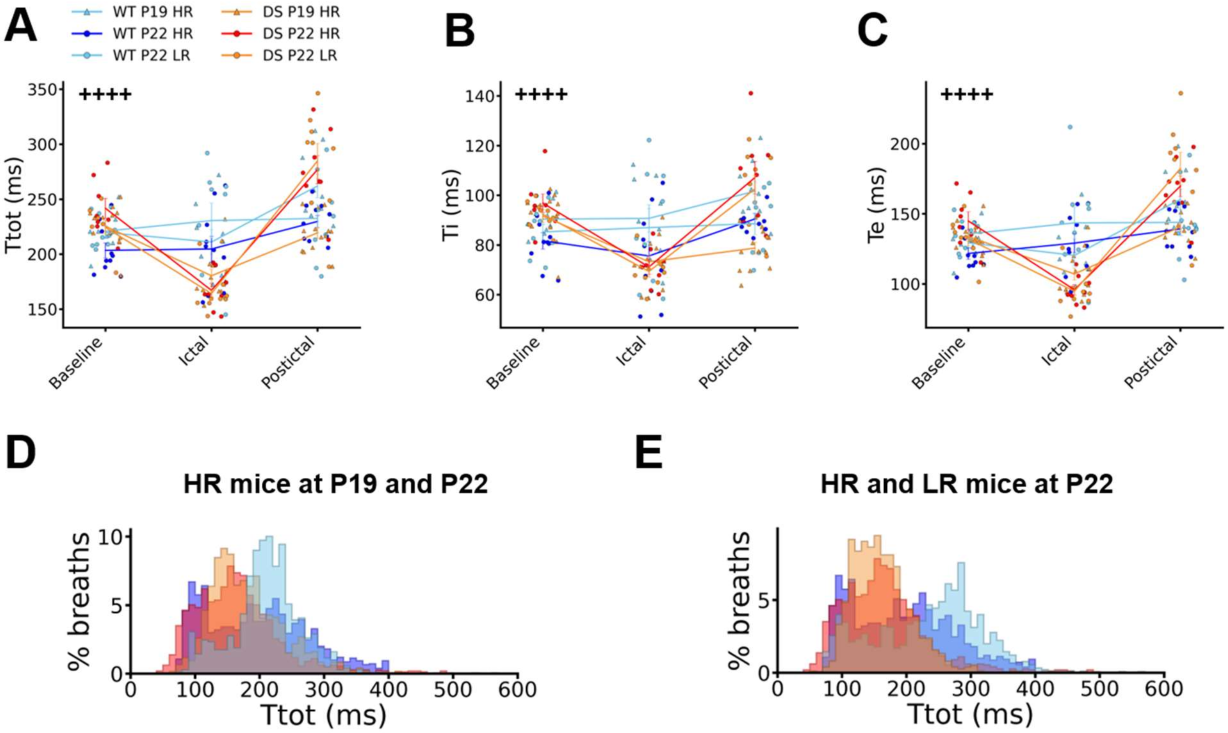


**(A)** Total breath-cycle duration (Ttot), **(B)** inspiratory time (Ti), and **(C)** expiratory time (Te) across baseline, ictal, and postictal periods in DS mice and corresponding recording intervals in WT controls. DS mice exhibited shorter breath-cycle durations during seizures, with genotype-dependent changes across periods (generalized estimating equations [GEE], genotype × period interactions: Ttot, Ti, and Te, all $p < 0.0001$). **(D)** Distributions of ictal Ttot in HR-protocol mice at P19 and P22, illustrating shorter breath-cycle durations in both DS groups relative to WT controls. **(E)** Distributions of ictal Ttot in HR and LR mice at P22, illustrating shorter breath-cycle durations in both DS groups relative to WT controls. WT distributions represent the corresponding recording intervals. Histogram colors identify the same experimental groups as the scatterplots. Breaths were pooled across mice without equal weighting by mouse. Apnea-classified breaths were excluded from timing calculations.

Sample sizes were WT HR P19, $n = 9$; WT HR P22, $n = 10$; WT LR P22, $n = 9$; DS HR P19, $n = 13$; DS HR P22, $n = 8$; and DS LR P22, $n = 9$. Points in A-C represent individual mice; lines connect group means across periods. Values are presented as mean ± SEM. Reported GEE results are Benjamini-Hochberg false discovery rate-adjusted. Plus signs indicate the specified model effects: ++++ $p < 0.0001$. Additional behavioral and respiratory measures and detailed statistical analyses are provided in **Tables S2-S3**.

### Figure S3. Behavioral seizure severity, duration, and apnea timing in DS HR P19, HR P22, and LR P22 groups.

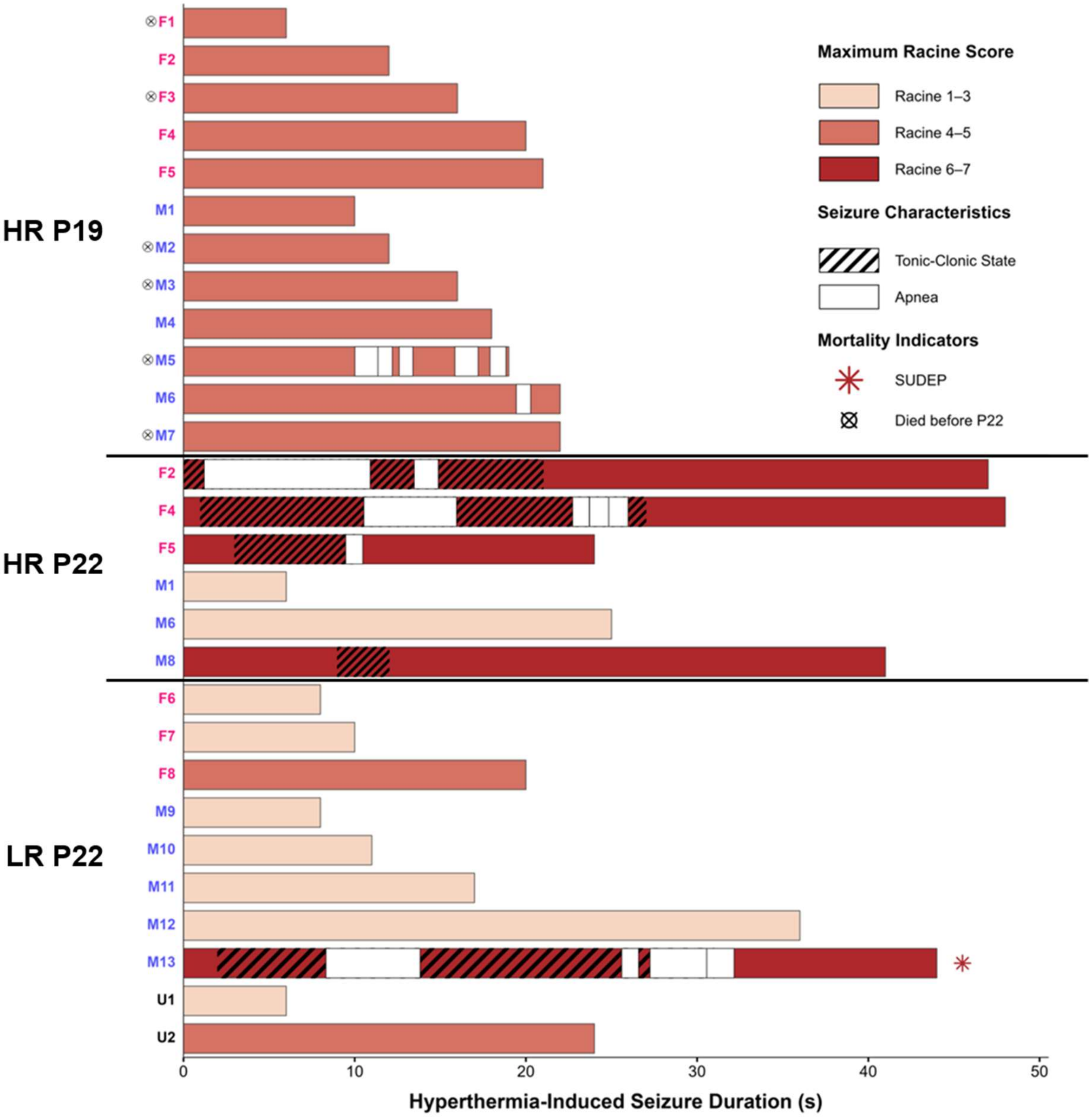


Each horizontal bar represents a recording session from a DS mouse and indicates the duration of behavioral seizure activity observed within the plethysmography chamber. Sessions are grouped by HR mice at P19 and P22 and LR mice at P22. Bar colors indicate the maximum Racine score observed during the seizure, categorized as scores 1-3, 4-5, or 6-7. Diagonal hatching identifies periods of tonic-clonic movements; white segments identify prolonged apneas lasting ≥ 800 ms. Mouse labels identify females (F), males (M), or mice of unspecified sex (U); repeated identifiers denote recordings from the same mouse. Asterisks identify witnessed SUDEP and crossed-circle symbols identify mice that died before P22. Additional behavioral measures and statistical comparisons are provided in **Table S2**.

### Figure S4. Rapid, rhythmic breathing precedes fatal apneas in DS mice.

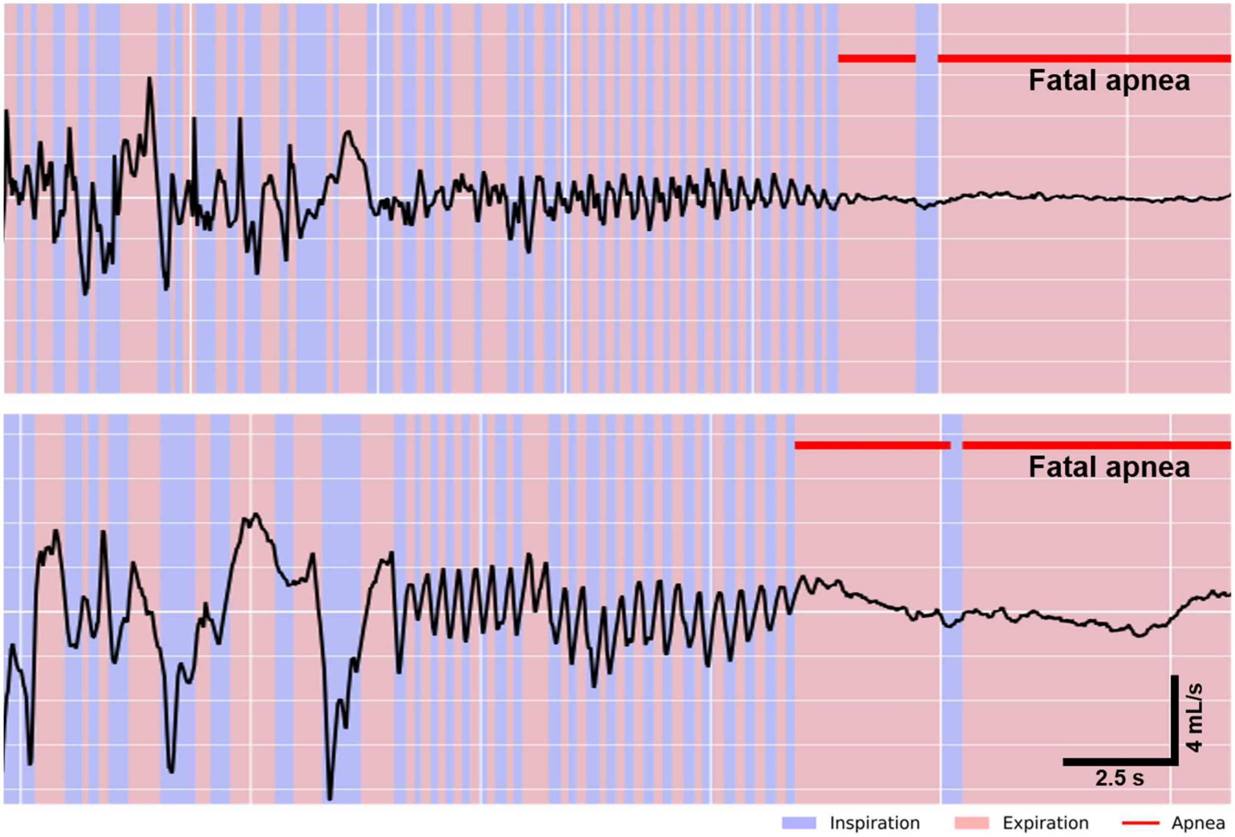


Representative plethysmography traces from two DS mice illustrating rapid, rhythmic breathing immediately prior to terminal apneas. Blue and peach shading identify inspiration and expiration, respectively; horizontal red bars indicate detected apneas. Scale bars, 2.5 s and 4 mL/s.

### Figure S5. HR DS mice do not exhibit increased c-Fos expression in the dentate gyrus or primary somatosensory cortex following hyperthermia-induced seizures.

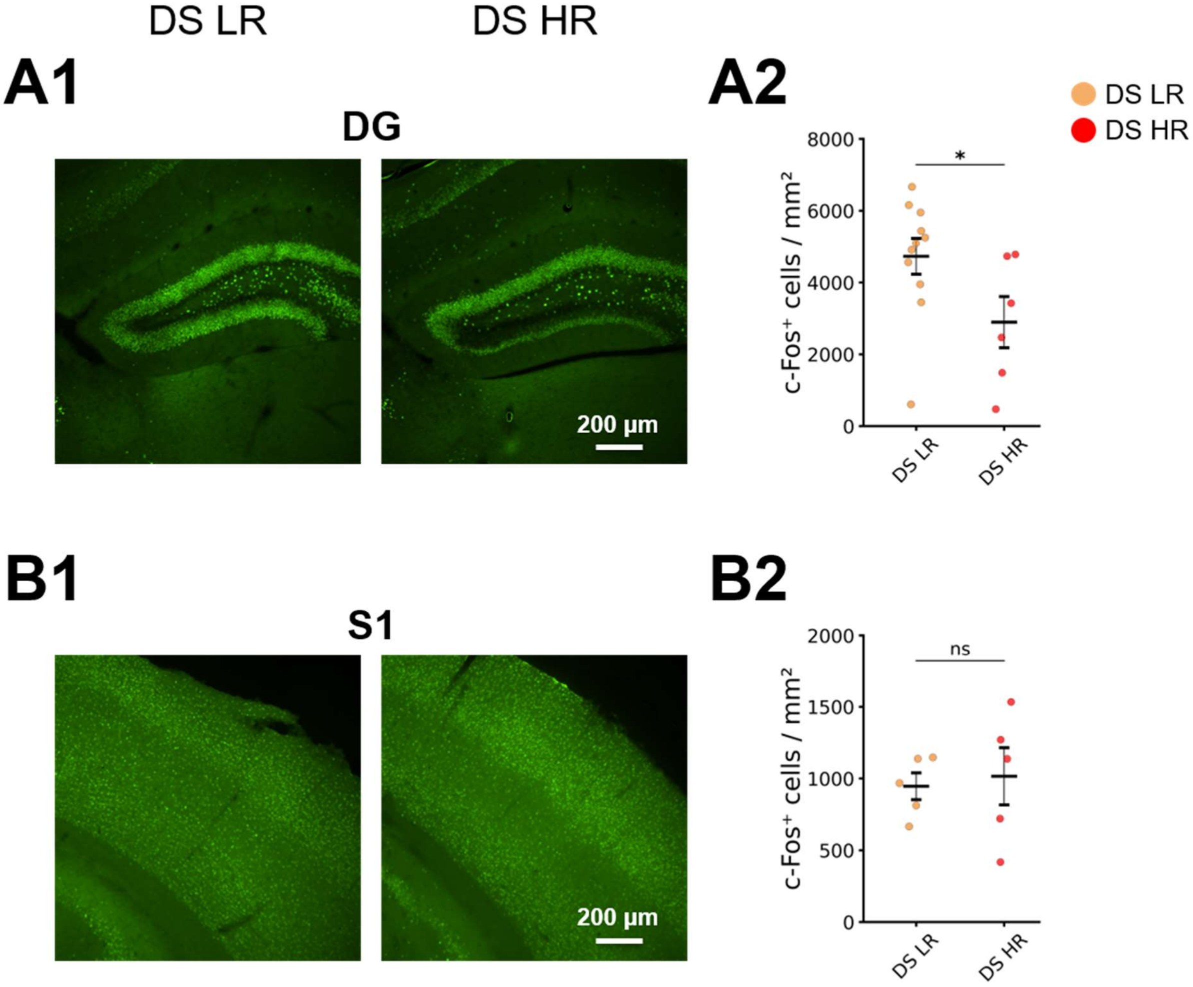


c-Fos immunostaining in the DG and S1 was compared between LR and HR DS mice perfused after hyperthermia-induced seizures at P22. Representative images of the DG **(A1)** and S1 **(B1)** are shown alongside quantification of c-Fos-positive cell density (cells/mm$^2$) in each region **(A2-B2)**. **(A2)** c-Fos+ cell density in the DG was lower in HR than LR mice (LR, $4732 \pm 499.8$; HR, $2896 \pm 713.1$ cells/mm$^2$; $p = 0.0488$, two-tailed unpaired t test). **(B2)** c-Fos+ cell density in S1 did not differ significantly between groups (LR, $946.5 \pm 93.26$; HR, $1016 \pm 199.1$ cells/mm$^2$; $p = 0.7603$, two-tailed unpaired t test).

Each point in A2-B2 represents one mouse, with cell densities averaged across sampled sections. Sample sizes (n, LR/HR) were: DG, 11/6; and S1, 5/5. Values and summary bars indicate mean ± standard error of the mean (SEM). * $p < 0.05$; ns, not significant.

### Figure S6. FFA does not reduce measured seizure outcomes in DS mice across evoked and spontaneous seizure paradigms.

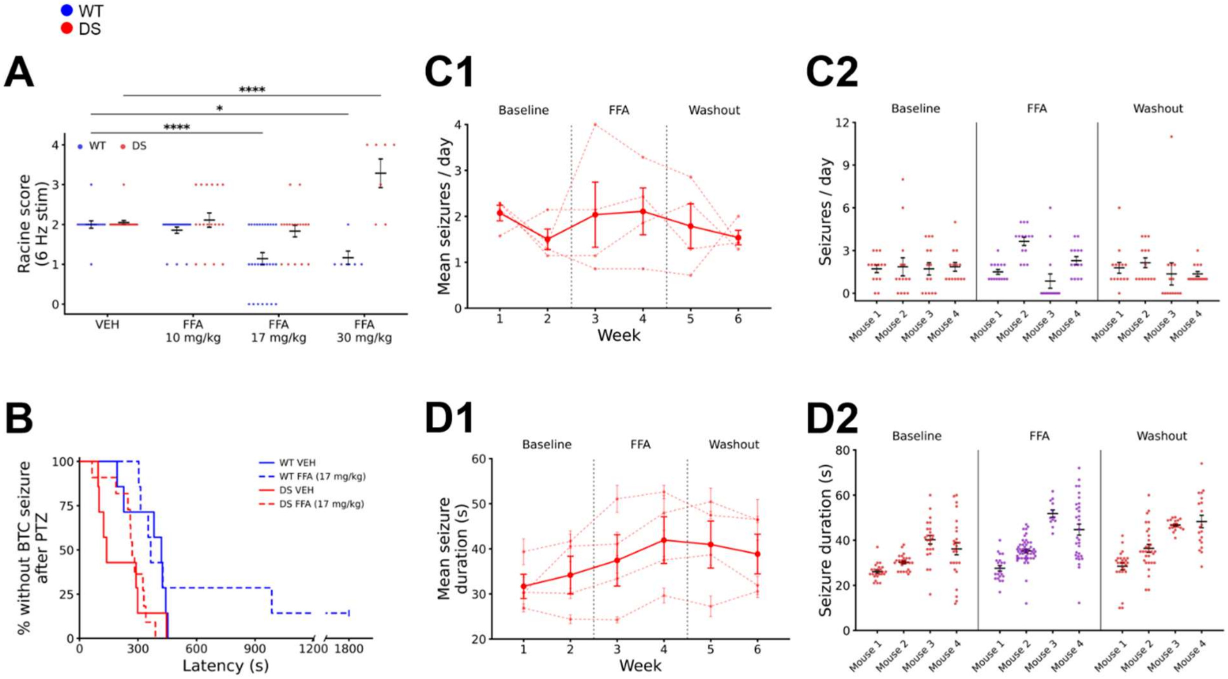


**(A)** Behavioral seizure outcomes following pretreatment with VEH or FFA (10, 17, or 30 mg/kg) followed by 6-Hz stimulation in WT and DS mice. Note that RS4 was assigned to mice that exhibited GTCS and died during the pretreatment interval (i.e., prior to stimulation); see Methods. Sample sizes for VEH, 10, 17, and 30 mg/kg were 16, 21, 28, and 6 WT mice and 20, 18, 18, and 7 DS mice, respectively. Points represent individual mice; values are presented as mean ± SEM. Two-way ANOVA identified significant effects of genotype ($F(1, 126) = 43.56$, $p < 0.0001$), FFA dose ($F(3, 126) = 8.64$, $p < 0.0001$), and a genotype × dose interaction ($F(3, 126) = 10.37$, $p < 0.0001$). Dunnett’s multiple-comparisons tests comparing each dose with VEH within genotype showed reduced Racine scores in WT mice at 17 mg/kg (adjusted $p < 0.0001$) and 30 mg/kg (adjusted $p = 0.0124$), but not 10 mg/kg (adjusted $p = 0.8168$). In DS mice, FFA increased Racine scores at 30 mg/kg (adjusted $p < 0.0001$), with no significant differences at 10 or 17 mg/kg (adjusted $p = 0.9817$ and 0.5709, respectively). Asterisks indicate comparisons with VEH within genotype: * $p < 0.05$; **** $p < 0.0001$. **(B)** Time to bilateral tonic-clonic seizures (BTC) following PTZ administration in WT and DS mice treated with VEH or FFA (17 mg/kg). Curves show the percentage of mice remaining free of BTC over time. Sample sizes were WT VEH, $n = 7$; WT FFA, $n = 7$; DS VEH, $n = 7$; and DS FFA, $n = 11$. One FFA-treated WT mouse remained free of BTC and was right-censored at 1,800 s. FFA did not significantly alter time to BTC in either genotype (log-rank [Mantel-Cox] tests: WT, $\chi^2(1) = 0.4771$, $p = 0.4897$; DS, $\chi^2(1) = 0.04336$, $p = 0.8350$). Median latencies to BTC were 420 and 365 s in VEH- and FFA-treated WT mice, respectively, and 139 and 270 s in VEH- and FFA-treated DS mice, respectively. **(C1-C2)** Spontaneous seizure frequency in DS mice monitored over 6 weeks, comprising 2 weeks each of baseline, FFA treatment, and washout ($n = 4$ mice). **(C1)** Weekly mean seizures per day. Dotted lines represent individual mice; solid symbols and error bars indicate the group mean ± SEM. **(C2)** Daily seizure counts for individual mice during each 2-week phase. Each cluster represents one mouse and contains its 14 daily seizure counts; summary bars indicate that mouse’s mean ± SEM. Statistical comparisons for both panels used total seizure counts pooled over each 2-week phase for each mouse, with measurements matched across phases and the mouse as the independent experimental unit. Seizure counts did not differ significantly across phases (one-way repeated-measures ANOVA with Geisser-Greenhouse correction, $F(1.140, 3.421) = 0.4561$, $p = 0.5673$). Dunnett’s multiple-comparisons tests showed no significant difference between baseline and FFA treatment (adjusted $p = 0.8412$) or baseline and washout (adjusted $p = 0.7428$). **(D1-D2)** Spontaneous seizure duration in DS mice monitored over 6 weeks, comprising 2 weeks each of baseline, FFA treatment, and washout ($n = 4$ mice). **(D1)** Weekly mean seizure duration. Dotted lines represent mean seizure duration for each mouse; solid symbols and error bars indicate the mean ± SEM across mice. **(D2)** Individual seizure durations for each mouse, pooled across each 2-week phase. Each cluster represents one mouse; summary bars indicate that mouse’s mean ± SEM. Statistical comparisons for both panels used one mean seizure duration per mouse per phase, with measurements matched across phases and the mouse as the independent experimental unit. Mean seizure duration differed significantly across phases (one-way repeated-measures ANOVA with Geisser-Greenhouse correction, $F(1.927, 5.780) = 7.457$, $p = 0.0256$), but Dunnett’s multiple-comparisons tests did not identify significant differences between baseline and FFA treatment (adjusted $p = 0.0893$) or baseline and washout (adjusted $p = 0.0695$).

### Figure S7. Behavioral seizure severity, duration, and apnea timing following chronic FFA or VEH treatment.

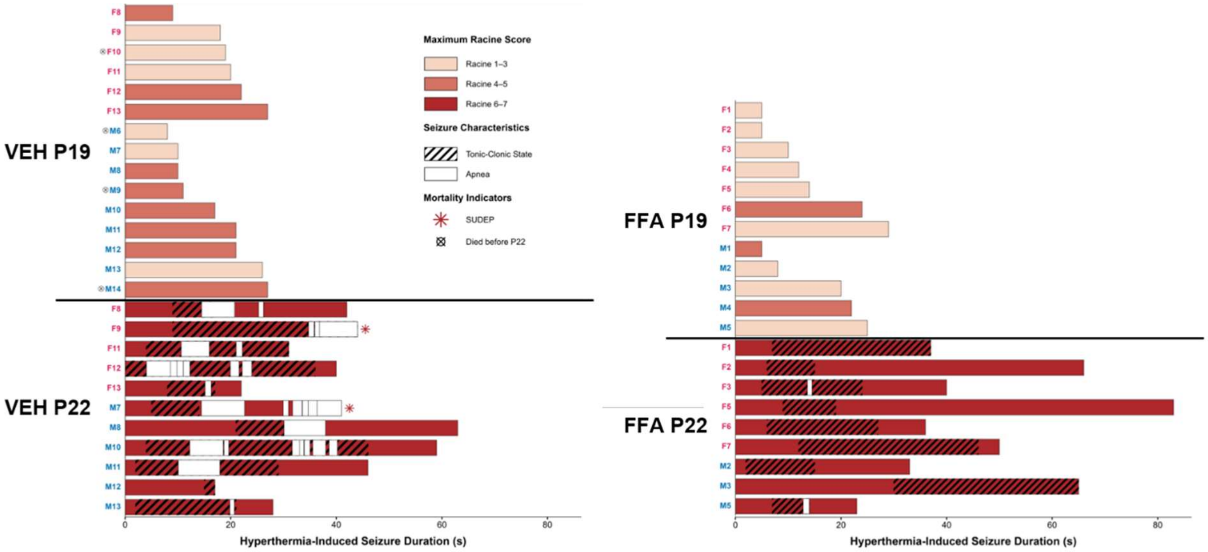


Each horizontal bar represents a recording session from a DS mouse and indicates the duration of behavioral seizure activity observed within the plethysmography chamber. Sessions are grouped by chronic FFA or VEH treatment at P19 and P22. Bar colors indicate the maximum Racine score observed during the seizure, categorized as scores 1-3, 4-5, or 6-7. Diagonal hatching identifies periods of tonic-clonic movements; white segments identify prolonged apneas lasting ≥ 800 ms. Mouse labels identify females (F) and males (M); repeated identifiers denote recordings from the same mouse. Asterisks identify witnessed SUDEP and crossed-circle symbols identify mice that died before P22. Additional behavioral measures and statistical comparisons are provided in **Table S8**.

### Figure S8. Behavioral seizure severity, duration, and apnea timing following acute FFA or vehicle treatment.

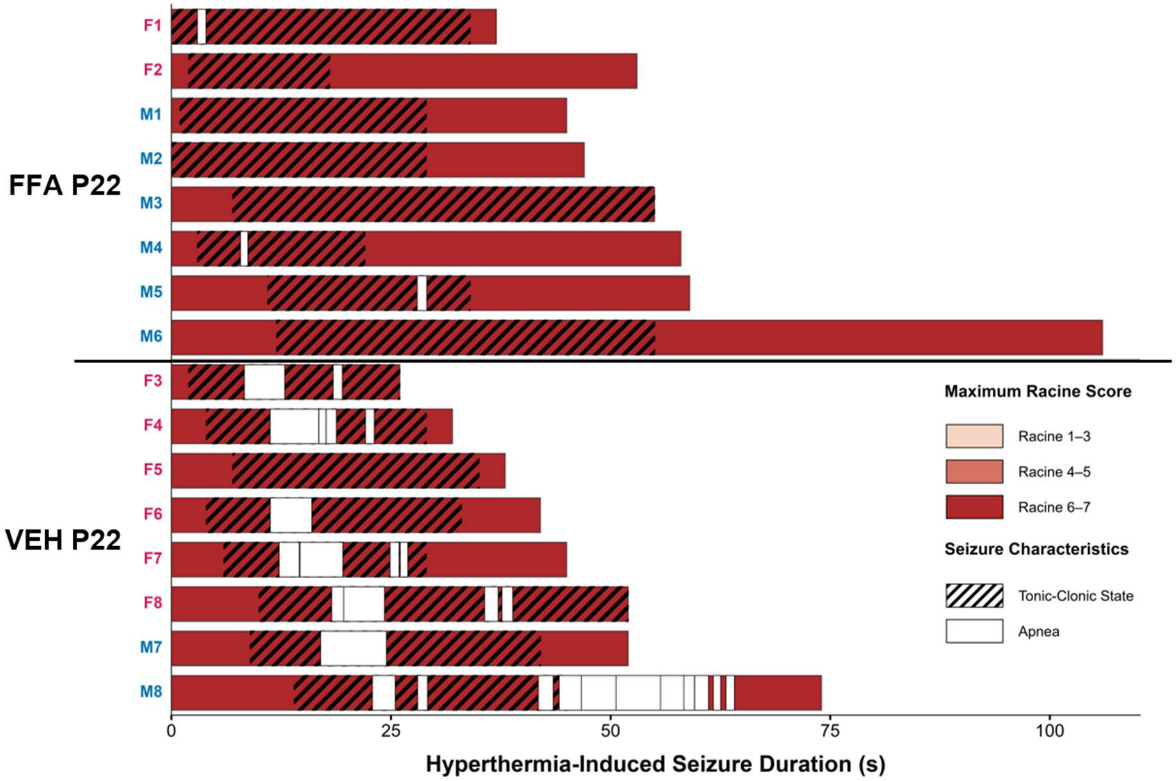


Each horizontal bar represents a recording session from a DS mouse and indicates the duration of behavioral seizure activity observed within the plethysmography chamber. Sessions are grouped by acute FFA or VEH treatment at P22. Bar colors indicate the maximum Racine score observed during the seizure, categorized as scores 1-3, 4-5, or 6-7. Diagonal hatching identifies periods of tonic-clonic movements; white segments identify prolonged apneas lasting ≥ 800 ms. Mouse labels identify females (F) and males (M). Additional behavioral measures and statistical comparisons are provided in **Table S10**.

### SUPPLEMENTAL TABLES

#### Table S1. Definitions and operational calculations of respiratory parameters.

| Category | Parameter | Definition | Operational calculation |
| --- | --- | --- | --- |
| Timing | Ti (ms) | Inspiratory time | Mean inspiratory duration among breaths not classified as apneas. |
| Timing | Te (ms) | Expiratory time | Mean expiratory duration among breaths not classified as apneas. |
| Timing | Ttot (ms) | Total breath-cycle time | Mean Ti+Te among breaths not classified as apneas. |
| Timing | Frequency (bpm) | Respiratory frequency | 60,000 divided by mean non-apneic Ttot; breaths per minute. |
| Pauses / duration | Apnea | Prolonged breath cycle | A breath with Ttot at least twice the mouse's baseline median Ttot AND at least 400 ms (Ttot ≥ max[2 × baseline median, 400 ms]). |
| Pauses / duration | Apnea or longest-breath duration (ms) | Apnea-duration comparison with fallback | Mean detected-apnea duration; if no apnea is detected, mean of the longest min(10,n) Ttot values. |
| Irregularity | IBI irregularity index | Inter-breath interval irregularity without apneas | Mean $\lvert Ttot\_n - Ttot\_n{+}1 \rvert / Ttot\_n{+}1$ over successive remaining breaths after excluding apnea-classified breaths. |
| Amplitude | PIF (mL/s) | Peak inspiratory flow | Mean centered peak inspiratory flow across accepted breaths. |
| Amplitude | PEF (mL/s) | Peak expiratory flow | Mean centered peak expiratory flow across accepted breaths. |
| Amplitude | Breath amplitude (mL/s) | Breath amplitude | Mean within-breath peak expiratory flow minus peak inspiratory flow (PEF − PIF). |
| Amplitude | Tv (mL) | Tidal volume | Mean estimated volume inspired per accepted breath. |
| Amplitude irregularity | Breath amplitude CV | Amplitude irregularity | Standard deviation divided by mean of the breath-amplitude distribution. |

For recordings without a detected apnea, the mean of the longest min(10, n) breath durations is used.

Definitions, units, and operational calculations for measures of respiratory timing, prolonged breath-cycle duration, timing irregularity, airflow amplitude, tidal volume, and amplitude irregularity. Apneas were operationally defined as breath cycles with a total duration at least twice the mouse’s baseline median breath-cycle duration and at least 400 ms. Apnea or longest-breath duration represents the mean duration of detected apneas; when no apnea was detected, the mean of the longest min(10, $n$) breath-cycle durations was used, where $n$ is the number of breaths. Ti, inspiratory time; Te, expiratory time; Ttot, total breath-cycle time; bpm, breaths per minute; PIF, peak inspiratory flow; PEF, peak expiratory flow; Tv, estimated tidal volume; CV, coefficient of variation. Breath amplitude was calculated as PEF-PIF. Breath amplitude CV was calculated as SD divided by mean breath amplitude across all accepted breaths, including apnea-classified breaths.

### Table S2. Seizure characteristics in HR and LR DS groups.

| Video measure | DS HR P19 | DS HR P22 | DS LR P22 | Statistical comparison(s) |
|---|---|---|---|---|
| Seizure threshold (°C) | 39.7±0.5 (13) | 38.5±0.3 (8) | 39.2±0.5 (11) | DS HR P22 - DS HR P19: paired t-test, p=0.033*<br>DS HR P22 - DS LR P22: Welch t-test, p=0.221 |
| Max Racine score | 4.0 [4.0, 4.0] (12) | 6.0 [6.0, 6.0] (9) | 3.0 [3.0, 3.8] (10) | DS HR P22 - DS HR P19: Wilcoxon signed-rank, p=0.062<br>DS HR P22 - DS LR P22: Mann-Whitney U, p=0.028* |
| Seizure duration (s) | 18.2±2.1 (13) | 36.2±3.5 (8) | 17.3±3.0 (11) | DS HR P22 - DS HR P19: paired t-test, p=0.017*<br>DS HR P22 - DS LR P22: Welch t-test, p=0.0009*** |
| Tonic-clonic duration (s) | 0.0 [0.0, 0.0] (12) | 7.0 [1.5, 16.5] (7) | 0.0 [0.0, 0.0] (10) | DS HR P22 - DS HR P19: paired t-test, p=0.055<br>DS HR P22 - DS LR P22: Mann-Whitney U, p=0.035* |

Values are mean±SEM (n), or median [IQR] (n) where shown. All tests are two-sided. * p<.05, ** p<.01, *** p<.001, **** p<.0001.

Seizure threshold temperature, maximum Racine score, seizure duration, and tonic-clonic duration in DS HR mice at P19 and P22 and DS LR mice at P22. Values are mean ± standard error of the mean (SEM) or median [25th, 75th percentiles], with sample sizes in parentheses. Within-HR comparisons between P19 and P22 used paired *t*-tests or Wilcoxon signed-rank tests, as indicated. Between-group comparisons used Welch’s *t*-tests or Mann-Whitney *U* tests. All tests were two-sided. * $p < 0.05$, ** $p < 0.01$, *** $p < 0.001$, and **** $p < 0.0001$.

### Table S3. Respiratory parameters in HR and LR WT and DS groups.

#### Part 1 – Timing, pauses, and timing irregularity

| Category | Parameter | Period | WT HR P19 | WT HR P22 | WT LR P22 | DS HR P19 | DS HR P22 | DS LR P22 | Across periods (GEE) | P22 ictal | P19/P22 ictal GEE | DS ictal post-hocs |
|---|---|---|---|---|---|---|---|---|---|---|---|---|
| Timing | Ti (ms) | Baseline | 90.4±2.2 (9) | 81.7±3.3 (10) | 85.2±3.0 (9) | 91.6±2.6 (13) | 96.8±3.7 (8) | 92.3±1.8 (9) | Period **** (p<0.0001)<br>G×period ++++ (p<0.0001)<br>G×risk×period (p=0.629) | HC3 ANOVA<br>Genotype (p=0.083)<br>Risk (p=0.970)<br>G×risk (p=0.328) | Genotype ** (p=0.005)<br>Age (p=0.178)<br>G×age (p=0.270) | HR P19 vs P22<br>GEE; p=0.561<br>HR vs LR P22<br>Welch t-test; p=0.632 |
| | | Ictal | 90.7±5.5 (9) | 75.6±5.8 (10) | 87.0±7.8 (9) | 73.2±2.6 (13) | 71.1±2.9 (8) | 69.3±2.3 (9) | | | | |
| | | Postictal | 101.7±3.9 (9) | 90.5±2.1 (10) | 88.6±4.4 (9) | 78.7±2.4 (13) | 107.1±6.6 (8) | 102.6±5.5 (9) | | | | |
| Timing | Te (ms) | Baseline | 129.3±3.7 (9) | 121.7±4.1 (10) | 135.7±3.8 (9) | 133.8±3.1 (13) | 144.9±6.6 (8) | 132.0±4.8 (9) | Period **** (p<0.0001)<br>G×period ++++ (p<0.0001)<br>G×risk×period (p=0.076) | HC3 ANOVA<br>Genotype **** (p<0.0001)<br>Risk (p=0.970)<br>G×risk (p=0.328) | Genotype **** (p<0.0001)<br>Age (p=0.822)<br>G×age (p=0.270) | HR P19 vs P22<br>GEE; p=0.073<br>HR vs LR P22<br>Welch t-test; p=0.851 |
| | | Ictal | 120.3±7.4 (9) | 129.1±6.8 (10) | 143.5±11.3 (9) | 107.1±4.3 (13) | 95.9±3.7 (8) | 94.8±4.5 (9) | | | | |
| | | Postictal | 160.3±7.1 (9) | 139.2±4.5 (10) | 143.9±9.2 (9) | 140.6±2.9 (13) | 169.7±7.4 (8) | 182.2±11.5 (9) | | | | |
| Timing | Ttot (ms) | Baseline | 219.7±5.6 (9) | 203.4±6.9 (10) | 220.9±5.2 (9) | 225.4±5.1 (13) | 241.7±9.1 (8) | 224.3±6.2 (9) | Period **** (p<0.0001)<br>G×period ++++ (p<0.0001)<br>G×risk×period (p=0.145) | HC3 ANOVA<br>Genotype *** (p=0.0002)<br>Risk (p=0.970)<br>G×risk (p=0.328) | Genotype *** (p=0.0002)<br>Age (p=0.339)<br>G×age (p=0.680) | HR P19 vs P22<br>GEE; p=0.143<br>HR vs LR P22<br>Welch t-test; p=0.749 |
| | | Ictal | 211.0±11.2 (9) | 204.7±11.7 (10) | 230.5±16.1 (9) | 180.3±6.1 (13) | 167.0±6.3 (8) | 164.1±6.2 (9) | | | | |
| | | Postictal | 262.0±10.6 (9) | 229.7±5.4 (10) | 232.5±12.7 (9) | 219.4±4.8 (13) | 276.9±12.7 (8) | 284.8±16.1 (9) | | | | |
| Timing | Frequency (bpm) | Baseline | 274.5±7.0 (9) | 297.9±9.5 (10) | 272.7±6.2 (9) | 268.0±6.7 (13) | 250.7±9.3 (8) | 269.3±8.2 (9) | Period **** (p<0.0001)<br>G×period ++++ (p<0.0001)<br>G×risk×period (p=0.092) | HC3 ANOVA<br>Genotype *** (p=0.0002)<br>Risk (p=0.970)<br>G×risk (p=0.328) | Genotype *** (p=0.0002)<br>Age (p=0.310)<br>G×age (p=0.680) | HR P19 vs P22<br>GEE; p=0.148<br>HR vs LR P22<br>Welch t-test; p=0.733 |
| | | Ictal | 290.5±14.8 (9) | 302.0±17.3 (10) | 272.7±22.6 (9) | 336.8±10.2 (13) | 362.8±13.6 (8) | 369.2±12.0 (9) | | | | |
| | | Postictal | 231.9±8.9 (9) | 262.5±6.2 (10) | 264.3±14.5 (9) | 275.1±6.1 (13) | 220.1±10.7 (8) | 217.3±14.8 (9) | | | | |
| Pauses / duration | Apnea or longest-breath duration (ms) | Baseline | 548.9±24.9 (9) | 513.3±21.2 (10) | 548.3±19.2 (9) | 533.5±15.6 (13) | 584.5±24.1 (8) | 532.9±20.1 (9) | Period (p=0.664)<br>G×period + (p=0.016)<br>G×risk×period ## (p=0.004) | ART<br>Genotype *** (p=0.0009)<br>Risk *** (p=0.0003)<br>G×risk *** (p=0.0004) | Genotype ** (p=0.001)<br>Age *** (p=0.0004)<br>G×age * (p=0.010) | HR P19 vs P22<br>GEE; p=0.006**<br>HR vs LR P22<br>ART-C; p<0.0001**** |
| | | Ictal | 266.9±14.0 (9) | 408.0±30.3 (10) | 382.0±35.7 (9) | 341.5±42.5 (13) | 1242.6±304.9 (8) | 236.7±12.4 (9) | | | | |
| | | Postictal | 506.6±13.9 (9) | 487.0±15.8 (10) | 538.4±21.5 (9) | 553.0±11.9 (13) | 594.9±32.9 (8) | 536.2±17.4 (9) | | | | |
| Irregularity | IBI irregularity index | Baseline | 0.130±0.008 (9) | 0.174±0.013 (10) | 0.173±0.014 (9) | 0.140±0.015 (13) | 0.130±0.012 (8) | 0.153±0.008 (9) | Period **** (p<0.0001)<br>G×period +++ (p=0.0001)<br>G×risk×period # (p=0.034) | HC3 ANOVA<br>Genotype * (p=0.014)<br>Risk ** (p=0.002)<br>G×risk * (p=0.044) | Genotype **** (p<0.0001)<br>Age **** (p<0.0001)<br>G×age (p=0.650) | HR P19 vs P22<br>GEE; p=0.002**<br>HR vs LR P22<br>Welch t-test; p=0.008** |
| | | Ictal | 0.117±0.025 (9) | 0.211±0.024 (10) | 0.164±0.022 (9) | 0.244±0.010 (13) | 0.362±0.038 (8) | 0.196±0.019 (9) | | | | |
| | | Postictal | 0.154±0.010 (9) | 0.167±0.009 (10) | 0.187±0.016 (9) | 0.259±0.011 (13) | 0.186±0.024 (8) | 0.161±0.027 (9) | | | | |

Values are mean±SEM (n). G = genotype. GEE symbols: * period, + G×period, # G×risk×period. Ictal comparisons use *. One/two/three/four symbols: p<.05/.01/.001/.0001. Raw p values for single-comparison DS post-hocs; BH-FDR otherwise. DS ictal post-hocs do not require a significant interaction.

#### Part 2 – Amplitude and amplitude irregularity

| Category | Parameter | Period | WT HR P19 | WT HR P22 | WT LR P22 | DS HR P19 | DS HR P22 | DS LR P22 | Across periods (GEE) | P22 ictal | P19/P22 ictal GEE | DS ictal post-hocs |
|---|---|---|---|---|---|---|---|---|---|---|---|---|
| Amplitude | PIF (mL/s) | Baseline | -1.147±0.134 (9) | -1.508±0.190 (10) | -1.773±0.229 (9) | -1.214±0.124 (13) | -1.170±0.099 (8) | -1.216±0.133 (9) | Period **** (p<0.0001)<br>G×period ++++ (p<0.0001)<br>G×risk×period # (p=0.015) | ART<br>Genotype (p=0.324)<br>Risk (p=0.181)<br>G×risk * (p=0.022) | Genotype ** (p=0.001)<br>Age *** (p=0.0002)<br>G×age (p=0.310) | HR P19 vs P22<br>GEE; p=0.002**<br>HR vs LR P22<br>ART-C; p=0.018* |
| | | Ictal | -0.909±0.086 (9) | -1.370±0.189 (10) | -1.512±0.229 (9) | -1.306±0.129 (13) | -2.052±0.221 (8) | -1.219±0.162 (9) | | | | |
| | | Postictal | -0.867±0.119 (9) | -1.339±0.132 (10) | -1.437±0.181 (9) | -1.071±0.094 (13) | -0.923±0.077 (8) | -0.785±0.090 (9) | | | | |
| Amplitude | PEF (mL/s) | Baseline | 0.745±0.086 (9) | 0.947±0.104 (10) | 1.032±0.109 (9) | 0.780±0.070 (13) | 0.733±0.045 (8) | 0.790±0.076 (9) | Period **** (p<0.0001)<br>G×period ++++ (p<0.0001)<br>G×risk×period ### (p=0.0003) | HC3 ANOVA<br>Genotype (p=0.324)<br>Risk (p=0.293)<br>G×risk * (p=0.011) | Genotype **** (p<0.0001)<br>Age *** (p=0.0008)<br>G×age * (p=0.024) | HR P19 vs P22<br>GEE; p=0.004**<br>HR vs LR P22<br>Welch t-test; p=0.014* |
| | | Ictal | 0.703±0.068 (9) | 0.809±0.103 (10) | 0.922±0.117 (9) | 0.906±0.073 (13) | 1.651±0.225 (8) | 0.852±0.092 (9) | | | | |
| | | Postictal | 0.570±0.077 (9) | 0.836±0.081 (10) | 0.893±0.107 (9) | 0.636±0.049 (13) | 0.607±0.051 (8) | 0.486±0.054 (9) | | | | |
| Amplitude | Breath amplitude (mL/s) | Baseline | 1.891±0.219 (9) | 2.455±0.293 (10) | 2.806±0.337 (9) | 1.994±0.193 (13) | 1.902±0.142 (8) | 2.006±0.208 (9) | Period **** (p<0.0001)<br>G×period ++++ (p<0.0001)<br>G×risk×period ## (p=0.003) | HC3 ANOVA<br>Genotype (p=0.324)<br>Risk (p=0.181)<br>G×risk * (p=0.018) | Genotype *** (p=0.0003)<br>Age *** (p=0.0002)<br>G×age (p=0.111) | HR P19 vs P22<br>GEE; p=0.001**<br>HR vs LR P22<br>Welch t-test; p=0.021* |
| | | Ictal | 1.612±0.151 (9) | 2.179±0.290 (10) | 2.434±0.335 (9) | 2.212±0.201 (13) | 3.704±0.446 (8) | 2.071±0.252 (9) | | | | |
| | | Postictal | 1.437±0.196 (9) | 2.175±0.210 (10) | 2.331±0.286 (9) | 1.708±0.144 (13) | 1.530±0.123 (8) | 1.272±0.143 (9) | | | | |
| Amplitude | Tv (mL) | Baseline | 0.049±0.006 (9) | 0.059±0.006 (10) | 0.073±0.008 (9) | 0.053±0.005 (13) | 0.056±0.003 (8) | 0.056±0.006 (9) | Period *** (p=0.0003)<br>G×period +++ (p=0.0006)<br>G×risk×period #### (p<0.0001) | HC3 ANOVA<br>Genotype (p=0.307)<br>Risk (p=0.073)<br>G×risk ** (p=0.004) | Genotype *** (p=0.0003)<br>Age *** (p=0.0002)<br>G×age * (p=0.024) | HR P19 vs P22<br>GEE; p<0.0001****<br>HR vs LR P22<br>Welch t-test; p=0.002** |
| | | Ictal | 0.046±0.007 (9) | 0.052±0.005 (10) | 0.069±0.011 (9) | 0.054±0.004 (13) | 0.088±0.008 (8) | 0.044±0.006 (9) | | | | |
| | | Postictal | 0.043±0.004 (9) | 0.060±0.005 (10) | 0.066±0.007 (9) | 0.044±0.002 (13) | 0.053±0.004 (8) | 0.045±0.004 (9) | | | | |
| Amplitude irregularity | Breath amplitude CV | Baseline | 0.220±0.010 (9) | 0.237±0.007 (10) | 0.285±0.013 (9) | 0.229±0.010 (13) | 0.213±0.012 (8) | 0.233±0.006 (9) | Period **** (p<0.0001)<br>G×period ++++ (p<0.0001)<br>G×risk×period #### (p<0.0001) | HC3 ANOVA<br>Genotype (p=0.233)<br>Risk ** (p=0.005)<br>G×risk *** (p=0.0002) | Genotype **** (p<0.0001)<br>Age **** (p<0.0001)<br>G×age ** (p=0.008) | HR P19 vs P22<br>GEE; p<0.0001****<br>HR vs LR P22<br>Welch t-test; p=0.001** |
| | | Ictal | 0.178±0.040 (9) | 0.243±0.017 (10) | 0.234±0.027 (9) | 0.249±0.020 (13) | 0.471±0.047 (8) | 0.191±0.017 (9) | | | | |
| | | Postictal | 0.284±0.017 (9) | 0.234±0.016 (10) | 0.266±0.023 (9) | 0.308±0.011 (13) | 0.333±0.030 (8) | 0.358±0.021 (9) | | | | |

Values are mean±SEM (n). G = genotype. GEE symbols: * period, + G×period, # G×risk×period. Ictal comparisons use *. One/two/three/four symbols: p<.05/.01/.001/.0001. Raw p values for single-comparison DS post-hocs; BH-FDR otherwise. DS ictal post-hocs do not require a significant interaction.

Respiratory parameters during baseline, ictal, and postictal periods in WT and DS HR mice at P19 and P22 and LR mice at P22. Values are mean ± standard error of the mean (SEM), with sample sizes in parentheses. Parameter definitions and operational calculations are provided in **Table S1**. Across-period effects were assessed using generalized estimating equations (GEE). P22 ictal genotype, risk-group, and interaction effects were assessed using analysis of variance with heteroskedasticity-consistent type 3 covariance estimates (HC3 ANOVA) or aligned rank transform (ART) analysis, as indicated. P19/P22 ictal genotype, age, and interaction effects were assessed using GEE. Age-based GEE analyses included all available measurements, including those from mice recorded at only one age. DS ictal comparisons used GEE, Welch’s *t*-tests, or aligned rank transform contrasts (ART-C), as indicated, and were not contingent on a significant interaction. Raw $p$ values are reported for single-comparison DS post-hoc tests; otherwise, $p$ values are Benjamini-Hochberg false discovery rate (FDR)-adjusted. G, genotype; ×, interaction. In the across-period GEE columns, asterisks denote period effects, plus signs denote genotype × period interactions, and hash signs denote genotype × risk × period interactions. Ictal comparisons use asterisks. One, two, three, or four repeated symbols indicate $p < 0.05$, 0.01, 0.001, or 0.0001, respectively.

### Table S4. Seizure characteristics in high-risk male and female DS mice at P22.

| Video measure | DS M P22 | DS F P22 | Statistical comparison(s) |
| --- | --- | --- | --- |
| Seizure threshold (°C) | 38.8±0.5 (8) | 38.9±0.3 (11) | M versus F: Welch t-test, p=0.885 |
| Max Racine score | 6.0 [6.0, 6.0] (14) | 6.0 [6.0, 6.0] (14) | M versus F: Mann-Whitney U, p=0.705 |
| Seizure duration (s) | 41.0 [33.0, 52.0] (13) | 43.5 [42.0, 46.8] (14) | M versus F: Mann-Whitney U, p=0.942 |
| Tonic-clonic duration (s) | 11.6±4.2 (11) | 20.5±3.6 (14) | M versus F: Welch t-test, p=0.123 |

Values are mean±SEM (n), or median [IQR] (n) where shown. All tests are two-sided. * p<.05, ** p<.01, *** p<.001, **** p<.0001.

Seizure threshold temperature, maximum Racine score, seizure duration, and tonic-clonic duration in HR male (M) and female (F) DS mice at P22. Sample sizes varied by outcome according to data availability, as indicated in parentheses. Values are mean ± standard error of the mean (SEM) or median [25th, 75th percentiles]. Male-female comparisons used two-sided Welch’s *t*-tests or Mann-Whitney *U* tests, as indicated. * $p < 0.05$, ** $p < 0.01$, *** $p < 0.001$, and **** $p < 0.0001$.

### Table S5. Respiratory parameters in high-risk male and female DS mice at P22.

#### Part 1 – Timing, pauses, and timing irregularity

| Category | Parameter | Period | DS M P22 | DS F P22 | Comparison |
|---|---|---|---|---|---|
| Timing | Ti (ms) | Baseline | 93.2±2.8 (12) | 91.5±2.9 (13) | Welch t-test; p=0.686 |
| | | Ictal | 71.9±2.8 (12) | 71.1±2.0 (13) | Welch t-test; p=0.923 |
| | | Postictal | 105.9±4.5 (12) | 107.5±2.9 (13) | Welch t-test; p=0.772 |
| Timing | Te (ms) | Baseline | 145.3±6.9 (12) | 156.3±8.2 (13) | Welch t-test; p=0.686 |
| | | Ictal | 99.2±4.8 (12) | 98.4±2.8 (13) | Welch t-test; p=0.923 |
| | | Postictal | 172.2±7.9 (12) | 186.7±5.1 (13) | Welch t-test; p=0.317 |
| Timing | Ttot (ms) | Baseline | 238.4±8.6 (12) | 247.9±9.5 (13) | Welch t-test; p=0.686 |
| | | Ictal | 171.1±7.5 (12) | 169.5±4.2 (13) | Welch t-test; p=0.923 |
| | | Postictal | 278.1±11.3 (12) | 294.3±6.7 (13) | Welch t-test; p=0.317 |
| Timing | Frequency (bpm) | Baseline | 255.1±8.7 (12) | 247.0±11.0 (13) | Welch t-test; p=0.686 |
| | | Ictal | 358.2±15.8 (12) | 356.5±8.8 (13) | Welch t-test; p=0.923 |
| | | Postictal | 220.0±9.7 (12) | 205.2±4.8 (13) | Welch t-test; p=0.317 |
| Pauses / duration | Apnea or longest-breath duration (ms) | Baseline | 569.0±22.3 (12) | 626.6±25.2 (13) | Welch t-test; p=0.100 |
| | | Ictal | 1462.9 [449.7, 1630.4] (12) | 1629.7 [1393.7, 1820.0] (13) | Mann–Whitney U; p=0.221 |
| | | Postictal | 568.9±25.2 (12) | 584.1±20.5 (13) | Welch t-test; p=0.643 |
| Irregularity | IBI irregularity index | Baseline | 0.180±0.020 (12) | 0.181±0.015 (13) | Welch t-test; p=0.964 |
| | | Ictal | 0.368±0.029 (12) | 0.374±0.026 (13) | Welch t-test; p=0.890 |
| | | Postictal | 0.184±0.017 (12) | 0.177±0.017 (13) | Welch t-test; p=0.776 |

Values are mean±SEM (n) for parametric comparisons and median [IQR] (n) for rank comparisons. Displayed p values are Benjamini–Hochberg FDR-adjusted; * p<.05, ** p<.01, *** p<.001, **** p<.0001.

#### Part 2 – Amplitude and amplitude irregularity

| Category | Parameter | Period | DS M P22 | DS F P22 | Comparison |
|---|---|---|---|---|---|
| Amplitude | PIF (mL/s) | Baseline | -1.101±0.085 (12) | -1.158±0.130 (13) | Welch t-test; p=0.855 |
| | | Ictal | -1.794±0.163 (12) | -2.028±0.208 (13) | Welch t-test; p=0.532 |
| | | Postictal | -0.835±0.069 (12) | -0.875±0.081 (13) | Welch t-test; p=0.834 |
| Amplitude | PEF (mL/s) | Baseline | 0.693±0.043 (12) | 0.679±0.060 (13) | Welch t-test; p=0.855 |
| | | Ictal | 1.290 [1.131, 1.693] (12) | 1.315 [1.232, 2.163] (13) | Mann–Whitney U; p=0.532 |
| | | Postictal | 0.581±0.049 (12) | 0.596±0.053 (13) | Welch t-test; p=0.834 |
| Amplitude | Breath amplitude (mL/s) | Baseline | 1.794±0.127 (12) | 1.838±0.189 (13) | Welch t-test; p=0.855 |
| | | Ictal | 2.936 [2.577, 3.742] (12) | 3.062 [2.678, 4.882] (13) | Mann–Whitney U; p=0.532 |
| | | Postictal | 1.415±0.116 (12) | 1.471±0.131 (13) | Welch t-test; p=0.834 |
| Amplitude | Tv (mL) | Baseline | 0.051±0.003 (12) | 0.052±0.005 (13) | Welch t-test; p=0.855 |
| | | Ictal | 0.078±0.007 (12) | 0.085±0.006 (13) | Welch t-test; p=0.532 |
| | | Postictal | 0.047±0.003 (12) | 0.052±0.004 (13) | Welch t-test; p=0.834 |
| Amplitude irregularity | Breath amplitude CV | Baseline | 0.219 [0.199, 0.247] (12) | 0.251 [0.227, 0.295] (13)* | Mann–Whitney U; p=0.047* |
| | | Ictal | 0.537 [0.456, 0.578] (12) | 0.536 [0.484, 0.555] (13) | Mann–Whitney U; p=0.978 |
| | | Postictal | 0.330±0.026 (12) | 0.313±0.022 (13) | Welch t-test; p=0.621 |

Values are mean±SEM (n) for parametric comparisons and median [IQR] (n) for rank comparisons. Displayed p values are Benjamini–Hochberg FDR-adjusted; * p<.05, ** p<.01, *** p<.001, **** p<.0001.

Respiratory parameters during baseline, ictal, and postictal periods in HR male (M) and female (F) DS mice at P22. Sample sizes varied by outcome according to data availability, as indicated in parentheses. Parameter definitions and operational calculations are provided in **Table S1**. Values are mean ± standard error of the mean (SEM) for parametric comparisons and median [25th, 75th percentiles] for rank-based comparisons. Male-female comparisons within each period used Welch’s *t*-tests or Mann-Whitney *U* tests, as indicated. Displayed *p* values are adjusted using the Benjamini-Hochberg false discovery rate procedure. * $p < 0.05$, ** $p < 0.01$, *** $p < 0.001$, and **** $p < 0.0001$.

### Table S6. Seizure characteristics at P19 in DS mice stratified by survival outcome.

| Video measure | DS P19 survived | DS P19 died | Statistical comparison(s) |
| --- | --- | --- | --- |
| Seizure threshold (°C) | 38.1±0.4 (15) | 39.9±0.6 (9) | DS P19 survived versus DS P19 died: Welch t-test, p=0.014* |
| Max Racine score | 4.0 [4.0, 4.0] (18) | 4.0 [4.0, 4.0] (9) | DS P19 survived versus DS P19 died: Mann-Whitney U, p=0.662 |
| Seizure duration (s) | 17.8±1.6 (19) | 15.3±2.3 (9) | DS P19 survived versus DS P19 died: Welch t-test, p=0.390 |
| Tonic-clonic duration (s) | 0.0±0.0 (18) | 0.0±0.0 (9) | DS P19 survived versus DS P19 died: not run, p=NA |

Values are mean±SEM (n), or median [IQR] (n) where shown. All tests are two-sided. * $p<.05$, ** $p<.01$, *** $p<.001$, **** $p<.0001$.

Seizure threshold temperature, maximum Racine score, seizure duration, and tonic-clonic duration measured at P19 in DS mice that survived to P22 ($n = 19$) or died before P22 ($n = 9$). Mice that died during seizure induction at P22 were included in the former group. Values are mean ± standard error of the mean (SEM) or median [25th, 75th percentiles], with sample sizes in parentheses. Comparisons used two-sided Welch’s $t$-tests or Mann-Whitney $U$ tests, as indicated. No statistical test was performed for tonic-clonic duration because all recorded values were zero. NA, not available because the test was not performed. * $p < 0.05$, ** $p < 0.01$, *** $p < 0.001$, and **** $p < 0.0001$.

### Table S7. Respiratory parameters at P19 in DS mice stratified by survival outcome.

#### Part 1 – Timing, pauses, and timing irregularity

| Category | Parameter | Period | DS P19 survived | DS P19 died | Comparison |
| --- | --- | --- | --- | --- | --- |
| Timing | Ti (ms) | Baseline | 90.0 [84.0, 95.6] (19) | 91.5 [85.1, 96.5] (9) | Mann–Whitney U; p=0.961 |
| | | Ictal | 70.6±2.1 (19) | 73.7±2.2 (9) | Welch t-test; p=0.672 |
| | | Postictal | 77.4±2.0 (19) | 72.5±2.1 (9) | Welch t-test; p=0.433 |
| Timing | Te (ms) | Baseline | 139.2±4.5 (19) | 138.5±9.5 (9) | Welch t-test; p=0.961 |
| | | Ictal | 104.6±3.7 (19) | 107.3±6.1 (9) | Welch t-test; p=0.711 |
| | | Postictal | 137.8 [129.7, 150.2] (19) | 142.0 [132.1, 144.0] (9) | Mann–Whitney U; p=1.000 |
| Timing | Ttot (ms) | Baseline | 228.6±5.3 (19) | 227.1±11.7 (9) | Welch t-test; p=0.961 |
| | | Ictal | 175.1±5.0 (19) | 180.9±6.9 (9) | Welch t-test; p=0.672 |
| | | Postictal | 215.0 [204.5, 223.2] (19) | 213.1 [202.0, 221.3] (9) | Mann–Whitney U; p=1.000 |
| Timing | Frequency (bpm) | Baseline | 265.2±6.5 (19) | 269.9±14.2 (9) | Welch t-test; p=0.961 |
| | | Ictal | 347.3±9.2 (19) | 335.3±12.1 (9) | Welch t-test; p=0.672 |
| | | Postictal | 276.4±6.9 (19) | 282.6±6.4 (9) | Welch t-test; p=1.000 |
| Pauses / duration | Apnea or longest-breath duration (ms) | Baseline | 546.3±18.0 (19) | 536.7±27.4 (9) | Welch t-test; p=0.773 |
| | | Ictal | 286.5 [233.7, 395.8] (19) | 263.6 [229.5, 306.8] (9) | Mann–Whitney U; p=0.731 |
| | | Postictal | 567.9±13.8 (19) | 548.6±25.4 (9) | Welch t-test; p=0.516 |
| Irregularity | IBI irregularity index | Baseline | 0.179±0.016 (19) | 0.172±0.018 (9) | Welch t-test; p=0.773 |
| | | Ictal | 0.246±0.011 (19) | 0.243±0.018 (9) | Welch t-test; p=0.883 |
| | | Postictal | 0.252 [0.230, 0.313] (19) | 0.308 [0.267, 0.323] (9) | Mann–Whitney U; p=0.140 |

Values are mean±SEM (n) for parametric comparisons and median [IQR] (n) for rank comparisons. Displayed p values are Benjamini–Hochberg FDR-adjusted; * $p<.05$, ** $p<.01$, *** $p<.001$, **** $p<.0001$.

#### Part 2 – Amplitude and amplitude irregularity

| Category | Parameter | Period | DS P19 survived | DS P19 died | Comparison |
| --- | --- | --- | --- | --- | --- |
| Amplitude | PIF (mL/s) | Baseline | -1.123 [-1.321, -0.927] (19) | -1.040 [-1.291, -1.026] (9) | Mann–Whitney U; p=1.000 |
| | | Ictal | -1.091 [-1.342, -0.825] (19) | -1.211 [-1.637, -0.957] (9) | Mann–Whitney U; p=0.698 |
| | | Postictal | -0.979±0.089 (19) | -1.018±0.142 (9) | Welch t-test; p=0.904 |
| Amplitude | PEF (mL/s) | Baseline | 0.718 [0.611, 0.796] (19) | 0.685 [0.631, 0.909] (9) | Mann–Whitney U; p=1.000 |
| | | Ictal | 0.748 [0.614, 0.920] (19) | 0.854 [0.744, 1.085] (9) | Mann–Whitney U; p=0.698 |
| | | Postictal | 0.585±0.048 (19) | 0.597±0.077 (9) | Welch t-test; p=0.904 |
| Amplitude | Breath amplitude (mL/s) | Baseline | 1.836 [1.537, 2.118] (19) | 1.745 [1.660, 2.200] (9) | Mann–Whitney U; p=1.000 |
| | | Ictal | 1.849 [1.457, 2.262] (19) | 2.074 [1.753, 2.722] (9) | Mann–Whitney U; p=0.698 |
| | | Postictal | 1.565±0.136 (19) | 1.614±0.219 (9) | Welch t-test; p=0.904 |
| Amplitude | Tv (mL) | Baseline | 0.054±0.006 (19) | 0.055±0.006 (9) | Welch t-test; p=1.000 |
| | | Ictal | 0.048±0.005 (19) | 0.051±0.005 (9) | Welch t-test; p=0.698 |
| | | Postictal | 0.042±0.004 (19) | 0.040±0.004 (9) | Welch t-test; p=0.904 |
| Amplitude irregularity | Breath amplitude CV | Baseline | 0.248 [0.212, 0.257] (19) | 0.255 [0.216, 0.271] (9) | Mann–Whitney U; p=0.461 |
| | | Ictal | 0.232 [0.210, 0.258] (19) | 0.214 [0.189, 0.292] (9) | Mann–Whitney U; p=0.623 |
| | | Postictal | 0.310 [0.283, 0.387] (19) | 0.326 [0.305, 0.342] (9) | Mann–Whitney U; p=0.523 |

Values are mean±SEM (n) for parametric comparisons and median [IQR] (n) for rank comparisons. Displayed p values are Benjamini–Hochberg FDR-adjusted; * $p<.05$, ** $p<.01$, *** $p<.001$, **** $p<.0001$.

Respiratory parameters during baseline, ictal, and postictal periods recorded at P19 in DS mice that survived to P22 (n = 19) or died before P22 (n = 9). Mice that died during seizure induction at P22 were included in the former group. Parameter definitions and operational calculations are provided in **Table S1**. Values are mean ± standard error of the mean (SEM) for parametric comparisons and median [25th, 75th percentiles] for rank-based comparisons, with sample sizes in parentheses. Survival-group comparisons within each period used Welch’s *t*-tests or Mann-Whitney *U* tests, as indicated. Displayed *p* values are adjusted using the Benjamini-Hochberg false discovery rate procedure. * $p < 0.05$, ** $p < 0.01$, *** $p < 0.001$, and **** $p < 0.0001$.

### Table S8. Seizure characteristics following chronic FFA or vehicle administration.

| Video measure | DS VEH P19 | DS VEH P22 | DS FFA P19 | DS FFA P22 | Statistical comparison(s) |
|---|---|---|---|---|---|
| Seizure threshold (°C) | 37.0±0.4 (5) | 39.8±0.6 (5) | 37.7±0.5 (7) | 39.4±0.8 (7) | Treatment: mixed ANOVA, $p=0.891$<br>Age: mixed ANOVA, $p=0.007$**<br>Interaction: mixed ANOVA, $p=0.384$<br>P19 vs P22 (VEH): paired t-test, $p=0.103$<br>P19 vs P22 (FFA): paired t-test, $p=0.236$<br>VEH vs FFA (P19): Welch t-test, $p=0.484$<br>VEH vs FFA (P22): Welch t-test, $p=0.639$ |
| Max Racine score | 4.0 [3.0, 4.0] (11) | 6.0 [6.0, 6.0] (11) | 3.0 [3.0, 3.2] (12) | 6.0 [6.0, 6.0] (12) | Treatment (P19): Mann-Whitney U, $p=0.073$<br>Treatment (P22): Mann-Whitney U, $p=0.147$<br>Age: Wilcoxon signed-rank, $p<0.0001$****<br>Interaction: Mann-Whitney U, $p=0.274$ |
| Seizure duration (s) | 15.5±1.8 (11) | 42.7±3.9 (11) | 16.3±2.8 (12) | 45.2±4.3 (12) | Treatment: mixed ANOVA, $p=0.571$<br>Age: mixed ANOVA, $p<0.0001$****<br>Interaction: mixed ANOVA, $p=0.820$<br>P19 vs P22 (VEH): paired t-test, $p=0.0007$***<br>P19 vs P22 (FFA): paired t-test, $p=0.0007$***<br>VEH vs FFA (P19): Welch t-test, $p=0.804$<br>VEH vs FFA (P22): Welch t-test, $p=0.804$ |
| Tonic-clonic duration (s) | 0.0±0.0 (11) | 13.1±4.7 (11) | 0.0±0.0 (9) | 16.6±4.6 (9) | Age: ART, $p<0.0001$****<br>Treatment: ART, $p=0.104$<br>Interaction: ART, $p=0.104$<br>P19 vs P22 (VEH): ART-C, $p=0.002$**<br>P19 vs P22 (FFA): ART-C, $p=0.001$**<br>VEH vs FFA (P19): ART-C, $p=1.000$<br>VEH vs FFA (P22): ART-C, $p=0.514$ |

Values are mean±SEM (n), or median [IQR] (n) where shown. All tests are two-sided. Post-hoc adjusted p values are shown where present; * $p<.05$, ** $p<.01$, *** $p<.001$, **** $p<.0001$.

Seizure threshold temperature, maximum Racine score, seizure duration, and tonic-clonic duration in DS mice receiving chronic FFA or VEH administration, evaluated at P19 and P22. For each behavioral outcome, analyses included only mice with measurements at both P19 and P22. Values are mean ± standard error of the mean (SEM) or median [25th, 75th percentiles], with sample sizes in parentheses. Treatment, age, and treatment × age effects were evaluated using mixed analysis of variance (ANOVA), aligned rank transform (ART) analysis, or the rank-based tests indicated in the table. Pairwise comparisons used paired *t*-tests, Welch’s *t*-tests, or aligned rank transform contrasts (ART-C), as indicated. All tests were two-sided; adjusted post-hoc *p* values are reported where applicable. * $p < 0.05$, ** $p < 0.01$, *** $p < 0.001$, and **** $p < 0.0001$.

### Table S9. Respiratory parameters following chronic FFA or vehicle administration.

#### Part 1 – Timing, pauses, and timing irregularity

| Category | Parameter | Period | WT VEH P22 | WT FFA P22 | DS VEH P22 | DS FFA P22 | Across periods (GEE) | Within ictal | DS VEH/FFA P22 post-hoc | Additional DS ictal comparisons |
|---|---|---|---|---|---|---|---|---|---|---|
| Timing | Ti (ms) | Baseline | 79.9±4.9 (8) | 89.1±5.1 (7) | 89.5±3.3 (9) | 110.9±2.3 (12) | Period **** (p<0.0001)<br>G×period ++++ (p<0.0001)<br>Tx×period @@@ (p=0.0001)<br>G×Tx×period (p=0.953) | ART<br>Genotype ** (p=0.004)<br>Treatment (p=0.078)<br>G×Tx (p=0.777) | ART-C; p=0.118 | VEH P19 vs P22<br>paired t-test; p=0.699<br>FFA P19 vs P22<br>paired t-test; p=0.010**<br>VEH vs FFA P19<br>Welch t-test; p=0.266 |
| | | Ictal | 89.3±8.3 (8) | 79.5±7.7 (7) | 71.2±2.7 (9) | 64.6±1.9 (12) | | | | |
| | | Postictal | 89.0±5.0 (8) | 92.7±4.1 (7) | 104.6±3.3 (9) | 115.5±4.3 (12) | | | | |
| Timing | Te (ms) | Baseline | 115.6±3.3 (8) | 165.7±10.4 (7) | 154.3±10.3 (9) | 174.5±7.8 (12) | Period **** (p<0.0001)<br>G×period ++++ (p<0.0001)<br>Tx×period @@@ (p=0.0003)<br>G×Tx×period (p=0.953) | ART<br>Genotype **** (p<0.0001)<br>Treatment (p=0.079)<br>G×Tx (p=0.777) | ART-C; p=0.144 | VEH P19 vs P22<br>paired t-test; p=0.699<br>FFA P19 vs P22<br>paired t-test; p=0.0005***<br>VEH vs FFA P19<br>Welch t-test; p=0.027* |
| | | Ictal | 145.6±12.4 (8) | 150.9±12.4 (7) | 98.0±5.4 (9) | 86.6±3.8 (12) | | | | |
| | | Postictal | 136.4±4.7 (8) | 190.0±7.9 (7) | 180.5±9.9 (9) | 204.3±11.6 (12) | | | | |
| Timing | Ttot (ms) | Baseline | 195.5±7.4 (8) | 254.8±13.6 (7) | 243.8±11.8 (9) | 285.4±9.2 (12) | Period **** (p<0.0001)<br>G×period ++++ (p<0.0001)<br>Tx×period @@@ (p=0.0001)<br>G×Tx×period (p=0.953) | HC3 ANOVA<br>Genotype **** (p<0.0001)<br>Treatment (p=0.091)<br>G×Tx (p=0.777) | Welch t-test; p=0.077 | VEH P19 vs P22<br>paired t-test; p=0.699<br>FFA P19 vs P22<br>paired t-test; p=0.0005***<br>VEH vs FFA P19<br>Welch t-test; p=0.027* |
| | | Ictal | 234.9±18.4 (8) | 230.3±19.0 (7) | 169.2±7.7 (9) | 151.1±5.7 (12) | | | | |
| | | Postictal | 225.5±8.5 (8) | 282.7±9.2 (7) | 285.1±12.3 (9) | 319.8±13.7 (12) | | | | |
| Timing | Frequency (bpm) | Baseline | 310.3±12.4 (8) | 239.5±12.5 (7) | 250.5±11.6 (9) | 212.4±6.3 (12) | Period **** (p<0.0001)<br>G×period ++++ (p<0.0001)<br>Tx×period @@@ (p=0.0003)<br>G×Tx×period (p=0.953) | ART<br>Genotype **** (p<0.0001)<br>Treatment (p=0.078)<br>G×Tx (p=0.777) | ART-C; p=0.095 | VEH P19 vs P22<br>paired t-test; p=0.699<br>FFA P19 vs P22<br>paired t-test; p=0.0005***<br>VEH vs FFA P19<br>Welch t-test; p=0.027* |
| | | Ictal | 269.5±26.4 (8) | 269.4±18.4 (7) | 360.8±17.0 (9) | 403.8±16.6 (12) | | | | |
| | | Postictal | 269.2±11.9 (8) | 213.6±6.9 (7) | 214.0±10.3 (9) | 191.7±8.8 (12) | | | | |
| Pauses / duration | Apnea or longest-breath duration (ms) | Baseline | 484.0±24.7 (8) | 619.0±57.1 (7) | 603.1±37.0 (9) | 700.4±33.8 (12) | Period ** (p=0.003)<br>G×period (p=0.115)<br>Tx×period (p=0.059)<br>G×Tx×period (p=0.104) | ART<br>Genotype **** (p<0.0001)<br>Treatment ** (p=0.001)<br>G×Tx *** (p=0.0002) | ART-C; p=0.021* | VEH P19 vs P22<br>Wilcoxon signed-rank; p=0.008**<br>FFA P19 vs P22<br>paired t-test; p=0.090<br>VEH vs FFA P19<br>Mann-Whitney U; p=0.150 |
| | | Ictal | 428.5±27.1 (8) | 519.8±37.6 (7) | 2026.8±760.4 (9) | 565.6±79.0 (12) | | | | |
| | | Postictal | 450.1±15.1 (8) | 555.7±33.1 (7) | 565.6±27.8 (9) | 658.8±46.3 (12) | | | | |
| Irregularity | IBI irregularity index | Baseline | 0.208±0.014 (8) | 0.223±0.013 (7) | 0.213±0.021 (9) | 0.128±0.019 (12) | Period **** (p<0.0001)<br>G×period ++++ (p<0.0001)<br>Tx×period (p=0.058)<br>G×Tx×period (p=0.379) | HC3 ANOVA<br>Genotype ** (p=0.006)<br>Treatment (p=0.135)<br>G×Tx (p=0.995) | Welch t-test; p=0.194 | VEH P19 vs P22<br>paired t-test; p=0.012*<br>FFA P19 vs P22<br>paired t-test; p=0.007**<br>VEH vs FFA P19<br>Welch t-test; p=0.612 |
| | | Ictal | 0.224±0.035 (8) | 0.278±0.049 (7) | 0.336±0.032 (9) | 0.389±0.023 (12) | | | | |
| | | Postictal | 0.220±0.025 (8) | 0.268±0.047 (7) | 0.196±0.024 (9) | 0.164±0.022 (12) | | | | |

Values are mean±SEM (n). G = genotype; Tx = treatment. GEE symbols: * period, + G×period, @ Tx×period, # G×Tx×period. Ictal comparisons use *. One/two/three/four symbols: p<.05/.01/.001/.0001. Raw p values for single-comparison DS post-hocs; BH-FDR otherwise. DS ictal post-hocs do not require a significant interaction. Additional comparisons are standalone tests; age comparisons use complete pairs.

#### Part 2 – Amplitude and amplitude irregularity

| Category | Parameter | Period | WT VEH P22 | WT FFA P22 | DS VEH P22 | DS FFA P22 | Across periods (GEE) | Within ictal | DS VEH/FFA P22 post-hoc | Additional DS ictal comparisons |
|---|---|---|---|---|---|---|---|---|---|---|
| Amplitude | PIF (mL/s) | Baseline | -1.736±0.289 (8) | -1.443±0.241 (7) | -1.108±0.165 (9) | -0.838±0.104 (12) | Period **** (p<0.0001)<br>G×period ++++ (p<0.0001)<br>Tx×period (p=0.170)<br>G×Tx×period (p=0.668) | ART<br>Genotype ** (p=0.008)<br>Treatment (p=0.966)<br>G×Tx (p=0.880) | ART-C; p=0.582 | VEH P19 vs P22<br>paired t-test; p=0.008**<br>FFA P19 vs P22<br>paired t-test; p=0.0001***<br>VEH vs FFA P19<br>Mann-Whitney U; p=0.294 |
| | | Ictal | -1.238±0.200 (8) | -1.276±0.218 (7) | -1.826±0.239 (9) | -1.686±0.166 (12) | | | | |
| | | Postictal | -1.309±0.220 (8) | -1.159±0.227 (7) | -0.835±0.109 (9) | -0.676±0.103 (12) | | | | |
| Amplitude | PEF (mL/s) | Baseline | 1.083±0.139 (8) | 0.834±0.117 (7) | 0.655±0.077 (9) | 0.533±0.065 (12) | Period **** (p<0.0001)<br>G×period ++++ (p<0.0001)<br>Tx×period (p=0.170)<br>G×Tx×period (p=0.668) | ART<br>Genotype *** (p=0.0003)<br>Treatment (p=0.966)<br>G×Tx (p=0.880) | ART-C; p=0.680 | VEH P19 vs P22<br>paired t-test; p=0.004**<br>FFA P19 vs P22<br>Wilcoxon signed-rank; p=0.0005***<br>VEH vs FFA P19<br>Mann-Whitney U; p=0.106 |
| | | Ictal | 0.794±0.096 (8) | 0.816±0.116 (7) | 1.431±0.184 (9) | 1.384±0.131 (12) | | | | |
| | | Postictal | 0.803±0.113 (8) | 0.651±0.112 (7) | 0.569±0.068 (9) | 0.456±0.071 (12) | | | | |
| Amplitude | Breath amplitude (mL/s) | Baseline | 2.819±0.427 (8) | 2.276±0.357 (7) | 1.763±0.242 (9) | 1.370±0.169 (12) | Period **** (p<0.0001)<br>G×period ++++ (p<0.0001)<br>Tx×period (p=0.170)<br>G×Tx×period (p=0.668) | ART<br>Genotype ** (p=0.002)<br>Treatment (p=0.966)<br>G×Tx (p=0.880) | ART-C; p=0.732 | VEH P19 vs P22<br>paired t-test; p=0.004**<br>FFA P19 vs P22<br>Wilcoxon signed-rank; p=0.0005***<br>VEH vs FFA P19<br>Mann-Whitney U; p=0.182 |
| | | Ictal | 2.032±0.295 (8) | 2.092±0.333 (7) | 3.257±0.422 (9) | 3.070±0.296 (12) | | | | |
| | | Postictal | 2.112±0.333 (8) | 1.810±0.338 (7) | 1.404±0.177 (9) | 1.132±0.174 (12) | | | | |
| Amplitude | Tv (mL) | Baseline | 0.065±0.008 (8) | 0.062±0.009 (7) | 0.048±0.005 (9) | 0.046±0.004 (12) | Period **** (p<0.0001)<br>G×period ++++ (p<0.0001)<br>Tx×period (p=0.787)<br>G×Tx×period (p=0.551) | HC3 ANOVA<br>Genotype * (p=0.019)<br>Treatment (p=0.966)<br>G×Tx (p=0.880) | Welch t-test; p=0.506 | VEH P19 vs P22<br>paired t-test; p=0.004**<br>FFA P19 vs P22<br>paired t-test; p<0.0001****<br>VEH vs FFA P19<br>Mann-Whitney U; p=0.182 |
| | | Ictal | 0.059±0.006 (8) | 0.054±0.006 (7) | 0.076±0.008 (9) | 0.070±0.005 (12) | | | | |
| | | Postictal | 0.057±0.006 (8) | 0.058±0.010 (7) | 0.048±0.005 (9) | 0.041±0.004 (12) | | | | |
| Amplitude irregularity | Breath amplitude CV | Baseline | 0.238±0.010 (8) | 0.267±0.020 (7) | 0.272±0.026 (9) | 0.211±0.016 (12) | Period **** (p<0.0001)<br>G×period ++++ (p<0.0001)<br>Tx×period (p=0.091)<br>G×Tx×period (p=0.376) | HC3 ANOVA<br>Genotype **** (p<0.0001)<br>Treatment (p=0.420)<br>G×Tx (p=0.502) | Welch t-test; p=0.876 | VEH P19 vs P22<br>paired t-test; p<0.0001****<br>FFA P19 vs P22<br>paired t-test; p<0.0001****<br>VEH vs FFA P19<br>Welch t-test; p=0.101 |
| | | Ictal | 0.256±0.026 (8) | 0.306±0.036 (7) | 0.522±0.032 (9) | 0.528±0.026 (12) | | | | |
| | | Postictal | 0.258±0.019 (8) | 0.301±0.039 (7) | 0.329±0.028 (9) | 0.350±0.041 (12) | | | | |

Values are mean±SEM (n). G = genotype; Tx = treatment. GEE symbols: * period, + G×period, @ Tx×period, # G×Tx×period. Ictal comparisons use *. One/two/three/four symbols: p<.05/.01/.001/.0001. Raw p values for single-comparison DS post-hocs; BH-FDR otherwise. DS ictal post-hocs do not require a significant interaction. Additional comparisons are standalone tests; age comparisons use complete pairs.

Respiratory parameters during baseline, ictal, and postictal periods in WT and DS mice at P22 following chronic FFA or VEH administration. Values are mean ± standard error of the mean (SEM), with sample sizes in parentheses. Parameter definitions and operational calculations are provided in **Table S1**. Across-period effects were assessed using generalized estimating equations (GEE). Ictal genotype, treatment, and interaction effects were assessed using analysis of variance with heteroskedasticity-consistent type 3 covariance estimates (HC3 ANOVA) or aligned rank transform (ART) analysis. DS VEH-FFA ictal comparisons at P22 used Welch’s *t*-tests or aligned rank transform contrasts (ART-C), as indicated, and were not contingent on a significant interaction. Additional DS ictal comparisons were conducted as standalone tests; P19-P22 age comparisons used complete pairs. Raw *p* values are reported for single-comparison DS post-hoc tests; otherwise, *p* values are Benjamini-Hochberg false discovery rate-adjusted. G, genotype; Tx, treatment; ×, interaction. In the across-period GEE columns, asterisks denote period effects, plus signs denote genotype × period interactions, at signs denote treatment × period interactions, and hash signs denote genotype × treatment × period interactions. Ictal comparisons use asterisks. One, two, three, or four repeated symbols indicate $p < 0.05$, 0.01, 0.001, or 0.0001, respectively.

### Table S10. Seizure characteristics following acute FFA or vehicle administration.

| Video measure | DS VEH P22 | DS FFA P22 | Statistical comparison(s) |
| --- | --- | --- | --- |
| Seizure threshold (°C) | 38.7±0.2 (6) | 38.2±0.3 (6) | VEH versus FFA: Welch t-test, p=0.257 |
| Max Racine score | 6.0 [6.0, 6.0] (8) | 6.0 [6.0, 6.0] (8) | VEH versus FFA: Not run, p=NA |
| Seizure duration (s) | 43.5 [42.8, 49.0] (8) | 55.0 [46.5, 60.0] (8) | VEH versus FFA: Mann-Whitney U, p=0.156 |
| Tonic-clonic duration (s) | 28.9±2.4 (7) | 31.3±5.2 (6) | VEH versus FFA: Welch t-test, p=0.680 |

Values are mean±SEM (n), or median [IQR] (n) where shown. All tests are two-sided. * $p<.05$, ** $p<.01$, *** $p<.001$, **** $p<.0001$.

Seizure threshold temperature, maximum Racine score, seizure duration, and tonic-clonic duration in DS mice at P22 following acute FFA or VEH administration. Values are mean ± standard error of the mean (SEM) or median [25th, 75th percentiles], with sample sizes in parentheses. Treatment comparisons used two-sided Welch’s *t*-tests or Mann-Whitney *U* tests, as indicated. No statistical test was performed for maximum Racine score. NA, not available because the test was not performed. * $p < 0.05$, ** $p < 0.01$, *** $p < 0.001$, and **** $p < 0.0001$.

### Table S11. Respiratory parameters following acute FFA or vehicle administration.

#### Part 1 – Timing, pauses, and timing irregularity

| Category | Parameter | Period | WT VEH P22 | WT FFA P22 | DS VEH P22 | DS FFA P22 | Across periods (GEE) | Within ictal | DS VEH/FFA P22 post-hoc |
|---|---|---|---|---|---|---|---|---|---|
| Timing | Ti (ms) | Baseline | 79.4±3.9 (11) | 80.7±5.1 (9) | 90.9±3.1 (8) | 77.8±3.4 (8) | Period **** (p<0.0001)<br>G×period ++++ (p<0.0001)<br>Tx×period @@ (p=0.007)<br>G×Tx×period (p=0.067) | HC3 ANOVA<br>Genotype *** (p=0.0008)<br>Treatment (p=0.120)<br>G×Tx (p=0.925) | Welch t-test; p=0.086 |
| | | Ictal | 84.4±5.6 (11) | 82.3±4.3 (9) | 72.3±3.6 (8) | 63.8±2.9 (8) | | | |
| | | Postictal | 91.8±3.5 (11) | 89.4±4.4 (9) | 108.8±3.7 (8) | 84.0±3.5 (8) | | | |
| Timing | Te (ms) | Baseline | 118.3±3.5 (11) | 132.0±3.9 (9) | 153.5±11.1 (8) | 117.6±6.8 (8) | Period **** (p<0.0001)<br>G×period ++++ (p<0.0001)<br>Tx×period @@@@ (p<0.0001)<br>G×Tx×period #### (p<0.0001) | HC3 ANOVA<br>Genotype **** (p<0.0001)<br>Treatment *** (p=0.0005)<br>G×Tx (p=0.925) | Welch t-test; p=0.004** |
| | | Ictal | 131.1±6.3 (11) | 110.7±3.3 (9) | 102.6±4.7 (8) | 83.1±2.5 (8) | | | |
| | | Postictal | 139.2±4.6 (11) | 138.8±3.6 (9) | 189.0±6.0 (8) | 114.6±3.9 (8) | | | |
| Timing | Ttot (ms) | Baseline | 197.7±6.7 (11) | 212.7±3.1 (9) | 244.4±13.0 (8) | 195.4±5.0 (8) | Period **** (p<0.0001)<br>G×period ++++ (p<0.0001)<br>Tx×period @@@@ (p<0.0001)<br>G×Tx×period #### (p<0.0001) | HC3 ANOVA<br>Genotype **** (p<0.0001)<br>Treatment ** (p=0.003)<br>G×Tx (p=0.925) | Welch t-test; p=0.012* |
| | | Ictal | 215.4±8.7 (11) | 193.0±4.4 (9) | 174.9±7.9 (8) | 146.9±5.3 (8) | | | |
| | | Postictal | 231.1±6.0 (11) | 228.2±3.7 (9) | 297.8±8.4 (8) | 198.5±4.5 (8) | | | |
| Timing | Frequency (bpm) | Baseline | 307.2±11.0 (11) | 282.5±4.1 (9) | 251.5±16.3 (8) | 308.5±7.9 (8) | Period **** (p<0.0001)<br>G×period ++++ (p<0.0001)<br>Tx×period @@ (p=0.003)<br>G×Tx×period # (p=0.025) | HC3 ANOVA<br>Genotype **** (p<0.0001)<br>Treatment ** (p=0.005)<br>G×Tx (p=0.838) | Welch t-test; p=0.012* |
| | | Ictal | 283.3±11.9 (11) | 312.2±7.2 (9) | 347.9±15.2 (8) | 412.7±16.4 (8) | | | |
| | | Postictal | 261.6±7.5 (11) | 263.5±4.4 (9) | 202.7±6.0 (8) | 303.2±6.5 (8) | | | |
| Pauses / duration | Apnea or longest-breath duration (ms) | Baseline | 493.5±16.6 (11) | 483.8±6.4 (9) | 608.8±30.3 (8) | 463.3±3.1 (8) | Period **** (p<0.0001)<br>G×period ++++ (p<0.0001)<br>Tx×period @@@@ (p<0.0001)<br>G×Tx×period #### (p<0.0001) | ART<br>Genotype **** (p<0.0001)<br>Treatment **** (p<0.0001)<br>G×Tx **** (p<0.0001) | ART-C; p=0.030* |
| | | Ictal | 413.6±36.3 (11) | 446.2±50.8 (9) | 1653.6±232.7 (8) | 546.5±36.2 (8) | | | |
| | | Postictal | 486.1±10.8 (11) | 469.4±10.4 (9) | 571.3±23.1 (8) | 455.0±4.7 (8) | | | |
| Irregularity | IBI irregularity index | Baseline | 0.220±0.010 (11) | 0.213±0.012 (9) | 0.196±0.018 (8) | 0.319±0.023 (8) | Period **** (p<0.0001)<br>G×period ++++ (p<0.0001)<br>Tx×period @@@ (p=0.0008)<br>G×Tx×period # (p=0.031) | HC3 ANOVA<br>Genotype **** (p<0.0001)<br>Treatment (p=0.182)<br>G×Tx (p=0.919) | Welch t-test; p=0.335 |
| | | Ictal | 0.188±0.025 (11) | 0.151±0.024 (9) | 0.420±0.025 (8) | 0.388±0.020 (8) | | | |
| | | Postictal | 0.184±0.014 (11) | 0.174±0.010 (9) | 0.157±0.011 (8) | 0.277±0.023 (8) | | | |

Values are mean±SEM (n). G = genotype; Tx = treatment. GEE symbols: * period, + G×period, @ Tx×period, # G×Tx×period. Ictal comparisons use *. One/two/three/four symbols: p<.05/.01/.001/.0001. Raw p values for single-comparison DS post-hocs; BH-FDR otherwise. DS ictal post-hocs do not require a significant interaction.

#### Part 2 – Amplitude and amplitude irregularity

| Category | Parameter | Period | WT VEH P22 | WT FFA P22 | DS VEH P22 | DS FFA P22 | Across periods (GEE) | Within ictal | DS VEH/FFA P22 post-hoc |
|---|---|---|---|---|---|---|---|---|---|
| Amplitude | PIF (mL/s) | Baseline | -1.282±0.195 (11) | -1.161±0.246 (9) | -1.118±0.139 (8) | -1.055±0.194 (8) | Period **** (p<0.0001)<br>G×period ++++ (p<0.0001)<br>Tx×period @@ (p=0.003)<br>G×Tx×period (p=0.101) | ART<br>Genotype **** (p<0.0001)<br>Treatment (p=0.245)<br>G×Tx (p=0.457) | ART-C; p=0.147 |
| | | Ictal | -0.922±0.136 (11) | -0.751±0.166 (9) | -1.881±0.251 (8) | -1.487±0.263 (8) | | | |
| | | Postictal | -1.058±0.146 (11) | -1.000±0.194 (9) | -0.811±0.086 (8) | -0.993±0.182 (8) | | | |
| Amplitude | PEF (mL/s) | Baseline | 0.791±0.101 (11) | 0.661±0.118 (9) | 0.672±0.065 (8) | 0.661±0.072 (8) | Period **** (p<0.0001)<br>G×period ++++ (p<0.0001)<br>Tx×period @@ (p=0.002)<br>G×Tx×period (p=0.101) | ART<br>Genotype **** (p<0.0001)<br>Treatment (p=0.268)<br>G×Tx (p=0.457) | ART-C; p=0.162 |
| | | Ictal | 0.597±0.062 (11) | 0.563±0.106 (9) | 1.501±0.200 (8) | 1.187±0.208 (8) | | | |
| | | Postictal | 0.651±0.070 (11) | 0.599±0.100 (9) | 0.593±0.068 (8) | 0.687±0.088 (8) | | | |
| Amplitude | Breath amplitude (mL/s) | Baseline | 2.073±0.296 (11) | 1.822±0.363 (9) | 1.791±0.202 (8) | 1.716±0.259 (8) | Period **** (p<0.0001)<br>G×period ++++ (p<0.0001)<br>Tx×period @@ (p=0.002)<br>G×Tx×period (p=0.101) | ART<br>Genotype **** (p<0.0001)<br>Treatment (p=0.245)<br>G×Tx (p=0.457) | ART-C; p=0.123 |
| | | Ictal | 1.519±0.196 (11) | 1.314±0.268 (9) | 3.382±0.451 (8) | 2.674±0.471 (8) | | | |
| | | Postictal | 1.710±0.215 (11) | 1.599±0.292 (9) | 1.404±0.152 (8) | 1.680±0.268 (8) | | | |
| Amplitude | Tv (mL) | Baseline | 0.048±0.005 (11) | 0.041±0.008 (9) | 0.051±0.006 (8) | 0.038±0.005 (8) | Period **** (p<0.0001)<br>G×period ++++ (p<0.0001)<br>Tx×period @ (p=0.042)<br>G×Tx×period (p=0.101) | HC3 ANOVA<br>Genotype **** (p<0.0001)<br>Treatment (p=0.147)<br>G×Tx (p=0.457) | Welch t-test; p=0.038* |
| | | Ictal | 0.039±0.005 (11) | 0.030±0.006 (9) | 0.081±0.007 (8) | 0.058±0.007 (8) | | | |
| | | Postictal | 0.047±0.006 (11) | 0.040±0.007 (9) | 0.048±0.004 (8) | 0.038±0.005 (8) | | | |
| Amplitude irregularity | Breath amplitude CV | Baseline | 0.250±0.005 (11) | 0.240±0.016 (9) | 0.258±0.013 (8) | 0.234±0.008 (8) | Period **** (p<0.0001)<br>G×period ++++ (p<0.0001)<br>Tx×period @ (p=0.019)<br>G×Tx×period ## (p=0.003) | HC3 ANOVA<br>Genotype **** (p<0.0001)<br>Treatment (p=0.466)<br>G×Tx (p=0.538) | Welch t-test; p=0.325 |
| | | Ictal | 0.264±0.028 (11) | 0.265±0.033 (9) | 0.551±0.016 (8) | 0.516±0.029 (8) | | | |
| | | Postictal | 0.235±0.007 (11) | 0.234±0.011 (9) | 0.301±0.031 (8) | 0.194±0.007 (8) | | | |

Values are mean±SEM (n). G = genotype; Tx = treatment. GEE symbols: * period, + G×period, @ Tx×period, # G×Tx×period. Ictal comparisons use *. One/two/three/four symbols: p<.05/.01/.001/.0001. Raw p values for single-comparison DS post-hocs; BH-FDR otherwise. DS ictal post-hocs do not require a significant interaction.

Respiratory parameters during baseline, ictal, and postictal periods in WT and DS mice at P22 following acute FFA or VEH administration. Values are mean ± standard error of the mean (SEM), with sample sizes in parentheses. Parameter definitions and operational calculations are provided in **Table S1**. Across-period effects were assessed using generalized estimating equations (GEE). Ictal genotype, treatment, and interaction effects were assessed using analysis of variance with heteroskedasticity-consistent type 3 covariance estimates (HC3 ANOVA) or aligned rank transform (ART) analysis. DS VEH-FFA ictal comparisons used Welch’s *t*-tests or aligned rank transform contrasts (ART-C), as indicated, and were not contingent on a significant interaction. Raw $p$ values are reported for single-comparison DS post-hoc tests; otherwise, $p$ values are Benjamini-Hochberg false discovery rate-adjusted. G, genotype; Tx, treatment; ×, interaction. In the across-period GEE columns, asterisks denote period effects, plus signs denote genotype × period interactions, at signs denote treatment × period interactions, and hash signs denote genotype × treatment × period interactions. Ictal comparisons use asterisks. One, two, three, or four repeated symbols indicate $p < 0.05$, 0.01, 0.001, or 0.0001, respectively.
